# Silent vocal tract mimicry during emotional voice perception

**DOI:** 10.64898/2026.12.03.771030

**Authors:** Leonardo Ceravolo, Manuela Filippa, Maël Mauchand, Daniel Huber, Garance Selosse, Rim Mokhtari, Sebastian Korb, Igor Leuchter, Didier Grandjean

## Abstract

Listening to another person’s voice recruits brain regions also engaged when we produce vocal expressions, suggesting that listeners covertly simulate what they hear. In vision, such simulation has a peripheral counterpart, facial mimicry, but whether listening moves the effector that produces the voice has never been tested. Using continuous nasal endoscopy, we show that listening to natural emotional vocalizations sets the listener’s vocal folds and arytenoid cartilages in motion. These movements were larger than for acoustically matched synthetic sounds and quiet breathing, and carried emotion-specific information that generalized across listeners. Crucially, fast movements during listening coincided in time with those made when producing the same vocalizations, but not for acoustic controls, including one preserving the voice’s amplitude envelope. Participants reported no awareness of these movements. These findings identify silent, automatic vocal tract mimicry during voice perception that may help listeners understand voices and prepare the tone of their reply.

**Teaser:** Listening to emotional voices silently sets the listener’s vocal folds in motion, a form of vocal tract mimicry.

## Introduction

Whether perceiving a voice engages the listener’s own vocal apparatus is a long-standing question. The motor theory of speech perception proposed that listeners perceive speech by reference to the articulatory gestures that produce it (1), and embodied accounts of emotion make a similar proposal for emotional expressions (2, 3). Yet the evidence has remained indirect, coming from brain activity, motor cortex excitability or facial muscles, never from the vocal effector—the larynx—during listening.

Emotional vocalizations are produced by fast, coordinated movements of the larynx. When a person shouts in anger or sighs with pleasure, the laryngeal muscles and cartilages tense, close and set the vocal folds vibrating in patterns specific to what is expressed (4–6). Listening to these expressions recruits a distributed network including superior temporal, inferior frontal and orbitofrontal cortices, insula, amygdala, basal ganglia, cerebellum and brainstem (7–14). Many of these regions, including motor and premotor areas, also contribute to producing emotional vocalizations (15–17). This overlap has been read as evidence that listening to an emotional voice could partly involve simulating the movements used to express it (2, 3), although no direct evidence exists to this day.

In the visual modality, facial mimicry provides evidence for a related, although distinct process. Watching someone smile or frown can activate the observer’s corresponding facial muscles, below the threshold of visible movement and outside awareness (18, 19). Interfering with these responses can impair expression recognition (20, 21), and their magnitude is associated with judgments of smile authenticity (22), with an identified cortical basis (23, 24). Evidence for comparable processes in the vocal tract are, at best, indirect. Listening to continuous speech increases the excitability of tongue muscles involved in articulation, as indexed by motor-evoked potentials (25), and perceiving and producing voice prosody recruit overlapping premotor brain regions (15). Even without vocalizing, intrinsic laryngeal muscles can be active during silent reading, although with a size and direction that vary across individuals (26). Relatedly, sensorimotor training can reshape speech imitation (27). Hearing a smiling voice triggers facial imitation (28), whereas preventing orofacial movement alters judgments of vocal emotion authenticity (29). We previously found that vibrations applied to the throat, resembling those generated during vocal production, influence vocal emotion recognition and its neural dynamics (30, 31). These findings suggest that the listener’s vocal apparatus may contribute to perception, but they rest on brain activity, motor excitability or facial and mouth muscles micro-activity. Their clinical implementation is therefore difficult. Whether covert simulation reaches the effector that generates the voice itself, and whether it reproduces the specific vocal gesture rather than following the energy of the sound, remains unknown.

The vocal folds, arytenoid cartilages that adduct and abduct them, and intrinsic laryngeal muscles control phonation through rapid, coordinated movements (5, 6, 32). They are anatomically and neurally distinct from the articulators studied so far: the intrinsic laryngeal muscles are innervated by the vagus nerve from the nucleus ambiguus, whereas the tongue is innervated by the hypoglossal nerve, and larynx and tongue have separate representations in sensorimotor cortex (6, 33, 34). In humans, laryngeal movements are driven by a dedicated laryngeal motor cortex with direct projections to the brainstem motor nuclei of the larynx (33), which encodes and causally controls vocal pitch during expression (35). Directly observing these structures during listening could therefore test whether vocal perception engages the peripheral machinery of vocal production. Unlike facial muscles, however, these structures cannot be observed externally. This invisibility also makes the larynx a decisive test case. Facial mimicry is visible, so its functions are confounded between social signaling and internal simulation (36). Laryngeal movements during listening would be hidden and silent, unable to signal anything to the speaker, and would therefore isolate the internal functions of mimicry.

To address this question, we directly recorded the larynx *in vivo* during voice listening and compared these responses with movements measured during vocal production, in the same participants. We show that natural voices evoke larger laryngeal movements than synthetic acoustic controls, that these responses carry emotion-specific information shared across listeners, and that their fast movements coincide in time with those made when producing the same vocalizations, but not for acoustic controls, including one preserving the voice’s amplitude envelope. These movements are very large (see Movie S1), and therefore go beyond following the energy of the sound: they partially reproduce the heard vocal gesture, in the effector that generates it. They provide a direct peripheral readout of vocal simulation, making its proposed roles in recognition and reply preparation empirically testable. To our knowledge, this is the first direct observation of the listener’s own vocal effector in motion during voice perception, and the responses are sizeable even in the raw endoscopic data.

## Results

### Natural voices evoke laryngeal movements

We first asked whether listening to natural voices evokes larger laryngeal movements than listening to synthetic sounds that preserve selected acoustic features. We tested this by using a flexible nasal endoscope to record laryngeal movements in 15 adults listening to natural voices and synthetic acoustic controls (Fig. 1A,C–E). Recordings were acquired at 25 frames per second, and movement was quantified using point tracking (velocity, 25,000 markers) and pixel-wise optical flow (flow magnitude, ∼1.6 million pixels in the field of view), both per-frame. These measures were entered in the models below (Methods).

**Fig. 1.**
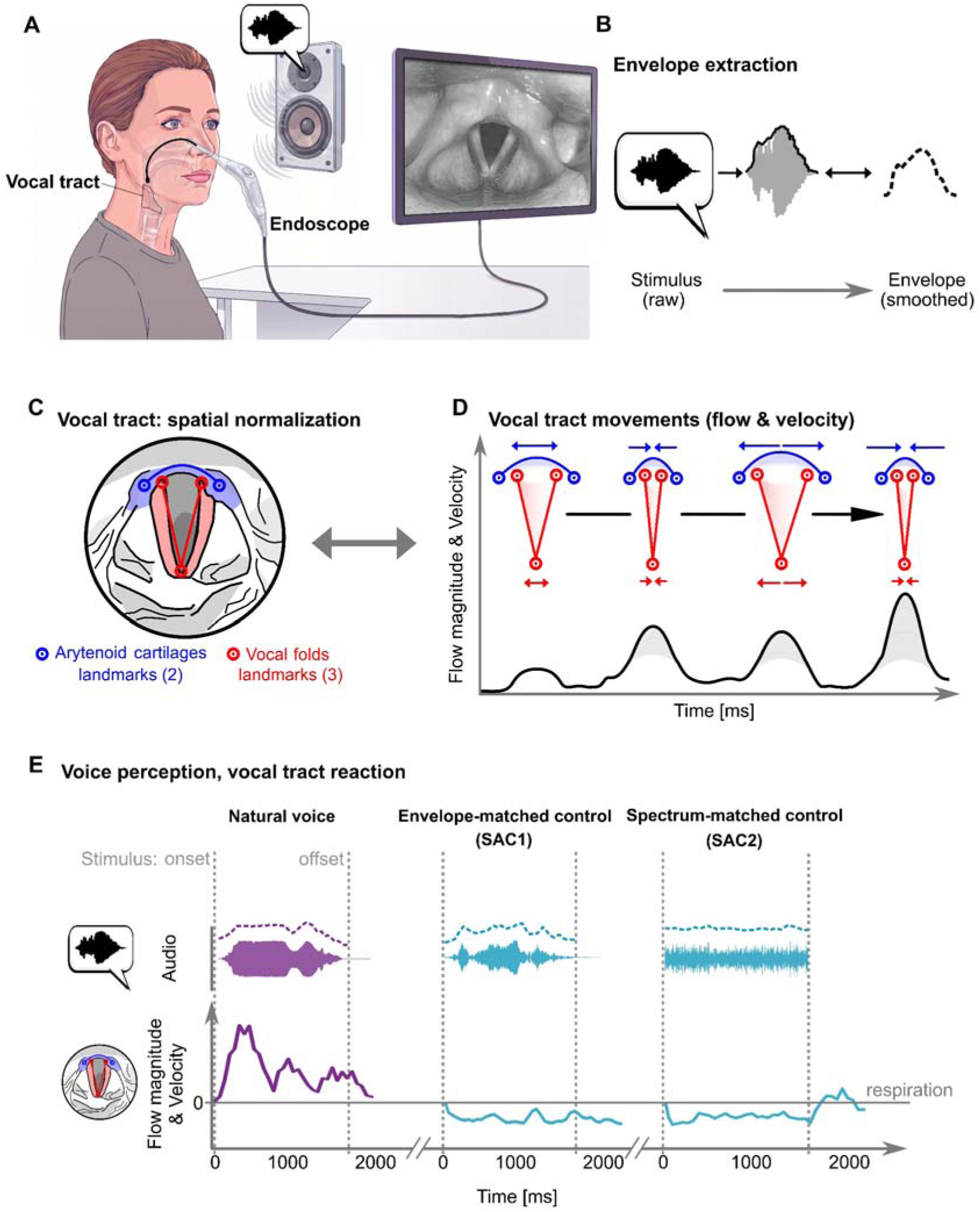
Endoscopic recording and quantification of laryngeal movements during voice perception. **A,** Schematic depiction of a participant listening to vocalizations through loudspeakers while a flexible nasal endoscope recorded the larynx at 25 frames/s. **B,** Extraction and smoothing of the acoustic envelope of the vocalizations. **C,** Registration to a common anatomical template using five landmarks: two on the arytenoid cartilages (blue) and three on the vocal folds (red). **D,** Schematic of movement quantification using point-tracking velocity (pixels/s; up to 25,000 points per frame) and pixel-wise optical flow magnitude (pixels/frame; all pixels). Arrows illustrate opening and closing movements. **E,** Example trials showing stimulus waveforms and acoustic envelopes (top) and corresponding laryngeal movement signals (bottom) for a natural voice (purple), an envelope-matched synthetic acoustic control (SAC1), and a spectrum-matched control (SAC2; both turquoise). Vertical gray dotted lines mark stimulus onset and offset; the horizontal gray line marks the respiration baseline (0). The first frame is the tracker reference and is 0 by construction.

Participants listened to two repetitions of 40 non-verbal vocalizations expressing anger, happiness, pleasure or a neutral state, taken from a validated database (37). Each voice was used to generate acoustic controls: one preserving only its loudness contour (Fig. 1B), filled with pink noise (envelope-matched acoustic control), and another one preserving only its spectrum, with the phase randomized (spectrum-matched acoustic control). Participants were instructed to listen attentively without vocalizing (Runs 1–3; Figs. 1A and 2A). Each trial was triggered manually by the experimenter at the end of a respiratory cycle.

**Fig. 2.**
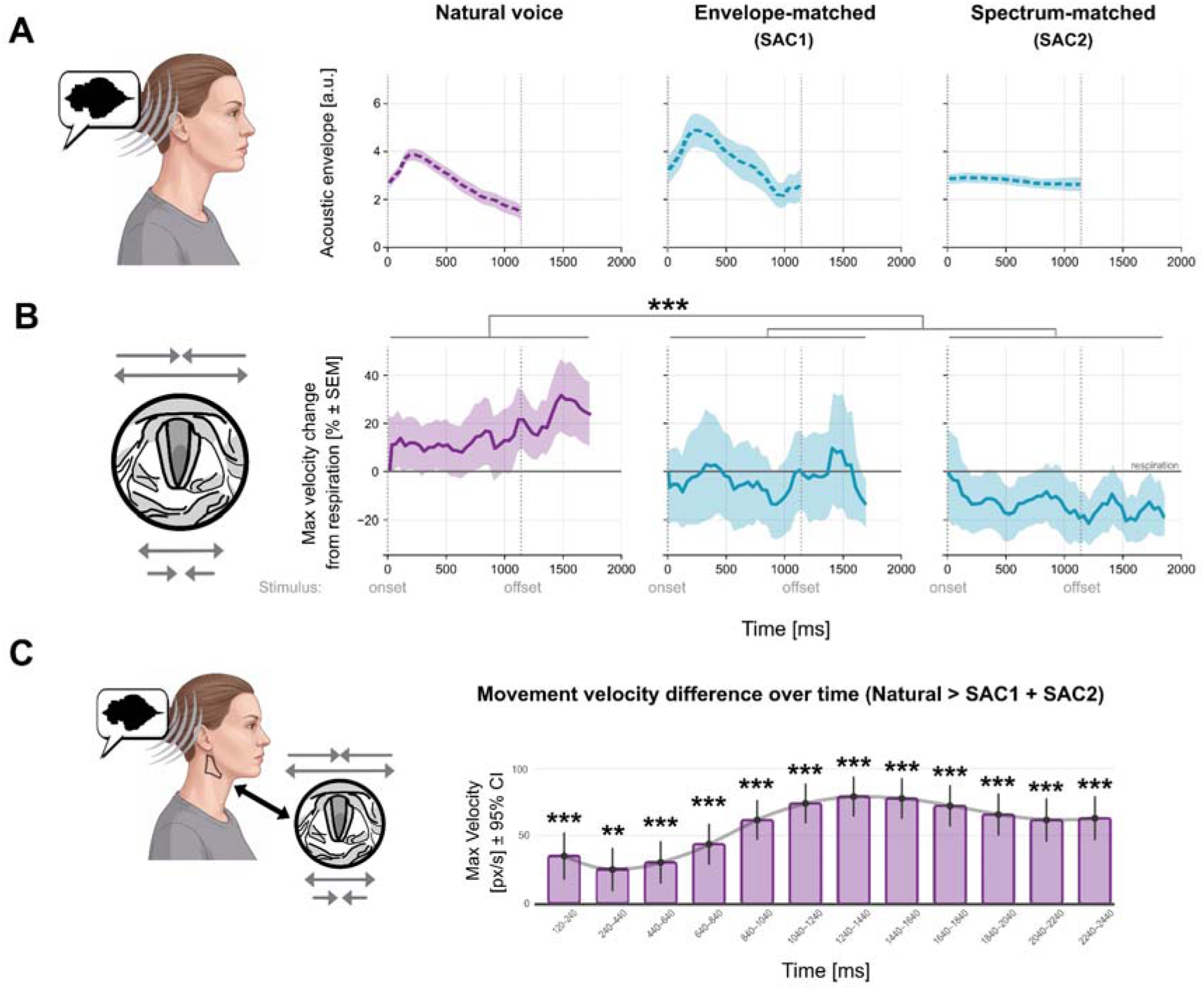
Natural voices evoke larger laryngeal responses than synthetic acoustic controls. **A,** Acoustic envelopes of natural voices (purple), envelope-modulated pink noise synthetic acoustic control (SAC1), and phase-randomized sounds preserving the original spectrum (SAC2) in arbitrary units (turquoise, dashed lines: means; shaded bands: SEM). **B,** Maximum point-tracking velocity as percentage change from each participant’s respiration baseline (segments without sound recorded before each perception run; grey line, 0%), mean ± SEM across the 11 participants with an artefact-free baseline. Trials with endoscope movement, swallowing, obstruction of the view or a movement starting before the voice, identified on video, are excluded. Tracker refresh frames are divided by the number of frames since the previous refresh; frames 1, 5, 11 and 18 (tracker reference and scheduled refreshes) are omitted; 5-frame smoothing; curves are shown while ≥ 75% of the trials are running, each value at (frame − 1) × 40 ms. **C,** Natural-minus-synthetic-acoustic-control difference in movement velocity (px/s ± 95% CI) within twelve ∼200 ms time bins spanning the trial, from the acoustic encoding model (Model 3, loudness at its mean). Natural voices drove significantly more movement velocity than their synthetic acoustic controls (SAC1+SAC2) in *every* bin (** *P* < 0.01, *** *P* < 0.001, BH-adjusted; per-bin values in table S6); the difference was smallest at 240–440 ms and rose to a plateau from about 1040 ms onward. Grey line, smoothed trend across bins (display only). Data are from 15 participants, with *N*_voices_=80 (40 trials repeated twice) and *N*_SAC_=40. Average number of trial video frames per participant is 6085, SD=881. Vertical gray dotted lines mark the stimulus onset and offset shown in each column. Bracket *** P<0.001, natural voices versus synthetic acoustic controls (Model 1, trial-level linear mixed model; table S1). Comparisons with respiration (paired Wilcoxon signed-rank tests) are shown in fig. S1.

Listening to natural voices evoked greater movements than either acoustic control (χ²(1)=47.7, *P*=4.9 × 10⁻¹²; *R*²*_m_*=0.11, *R*²*_c_*=0.34; Fig. 2B, table S1, movie S1). The advantage held in most emotion categories (pleasure, *d*=0.51; anger, *d*=0.50; neutral, *d*=0.38, all *P*≤0.002; happiness, *d*=0.10, *P*=1.00; table S2). To rule out that these movements reflect breathing, we recorded segments without sound, starting at the end of an exhalation as the trials did, before each perception run (respiration baseline). Large, fast movements (> 2,000 px/s) were more frequent during natural voices than during respiration (0.36 vs 0.08 per second; Wilcoxon P=0.001), and than during acoustic controls (0.14 per second; P=0.014), whereas acoustic controls did not differ from respiration (P=0.38; > 3,000 px/s: natural vs respiration P=0.042, controls vs respiration P=0.62; Fig. 2B, fig. S1).

To determine whether measured acoustic differences could account for this response, we included ten spectral and temporal acoustic covariates in the model. The natural-synthetic acoustic controls difference remained (χ²(1)=59.0, *P*=1.6 × 10□¹□) and varied across emotion categories (emotion × voice type, χ²(3)=12.8, *P*=0.005; table S1 and table S2). Thus, the measured acoustic covariates did not account for the larger response to natural voices. When questioned after the session, no participant reported feeling or intentionally producing any laryngeal movements during listening (Methods).

### Movements track the shape of the voice

Having established a larger response to natural voices, we next asked how laryngeal movements relate to the unfolding acoustic signal. We first tested whether movement velocity covaried with the stimulus envelope, a measure of its changing amplitude. The moment-to-moment envelope of the stimulus strongly predicted laryngeal movement velocity (χ²(1)=102.8, *P*<2.2 × 10□¹□; see also tables S3 and S4). This relationship depended on voice type and emotion (loudness × voice type × emotion, χ²(3)=9.0, *P*=0.030), and natural voices exceeded synthetic acoustic controls in every emotion (table S5).

For natural voices, laryngeal activity remained elevated while the acoustic envelope decayed, the two curves separating progressively across the trial (Fig. 2A,B,C; table S6). Movements for both synthetic acoustic controls were small and declined with the sound, and the largest natural-over-acoustic controls differences occurred between 1240 and 1640 ms (Fig. 2C, table S6). To determine whether these temporal patterns depended on the emotion, we compared movement time courses across emotion categories and voice types. The temporal profile of the response was itself emotion-specific, and only for natural voices (emotion × voice type × time, χ²(15)=94.99, *P*=1.2 × 10⁻¹³; table S7). For natural voices, the fitted time courses for anger, neutral and pleasure peaked early, about 560–640 ms after onset, then declined, neutral and pleasure rising again late in the trial. Responses to happiness rose more slowly, to a broader peak around 880 ms, then declined gradually. Happiness was the only category containing multisyllabic vocalizations, which may contribute to this temporal profile.

### Vocal folds and arytenoids move the most

We next asked which specific laryngeal structures contributed to the response. To localize the movements, we used two complementary analyses. First, a data-driven leave-one-out search identified pixels showing the most consistent natural-over-synthetic difference in the remaining participants. The analysis of these independently selected regions confirmed greater movement for natural voices (χ²(1)=46.6, *P*=8.6 × 10⁻¹²; with by-participant random slopes, χ²(1)=4.49, *P*=0.034; table S8, congruent with table S2). Within those pixels, stimulus envelope also predicted movement flow magnitude (χ²(1)=286.7, *P*<2.2 × 10□¹□): this region, which lies within the vocal folds and arytenoid cartilages, tracks the vocal nature of the sound and its energy envelope.

Second, we registered each trial to a common template with five laryngeal landmarks (Fig. 1C,D), and flow magnitude was re-extracted inside manually delineated vocal fold and arytenoid masks (∼9,000 landmarks in total). Spatial movement differences concentrated around the glottis (table S10). Natural-over-synthetic flow differences depended on emotion (voice type × emotion × structure, χ²(3)=19.6, *P*=2.1 × 10□□; even more strongly with by-participant random slopes, χ²(3)=39.4, *P*=1.4 × 10□□; table S9). It was largest for anger in both structures (Fig. 3; table S10). Its overall size and its distribution between the two structures, however, varied considerably across participants (table S10). The structures that move during listening are therefore the primary phonatory structures, and they move differently along time for distinct emotions.

**Fig. 3.**
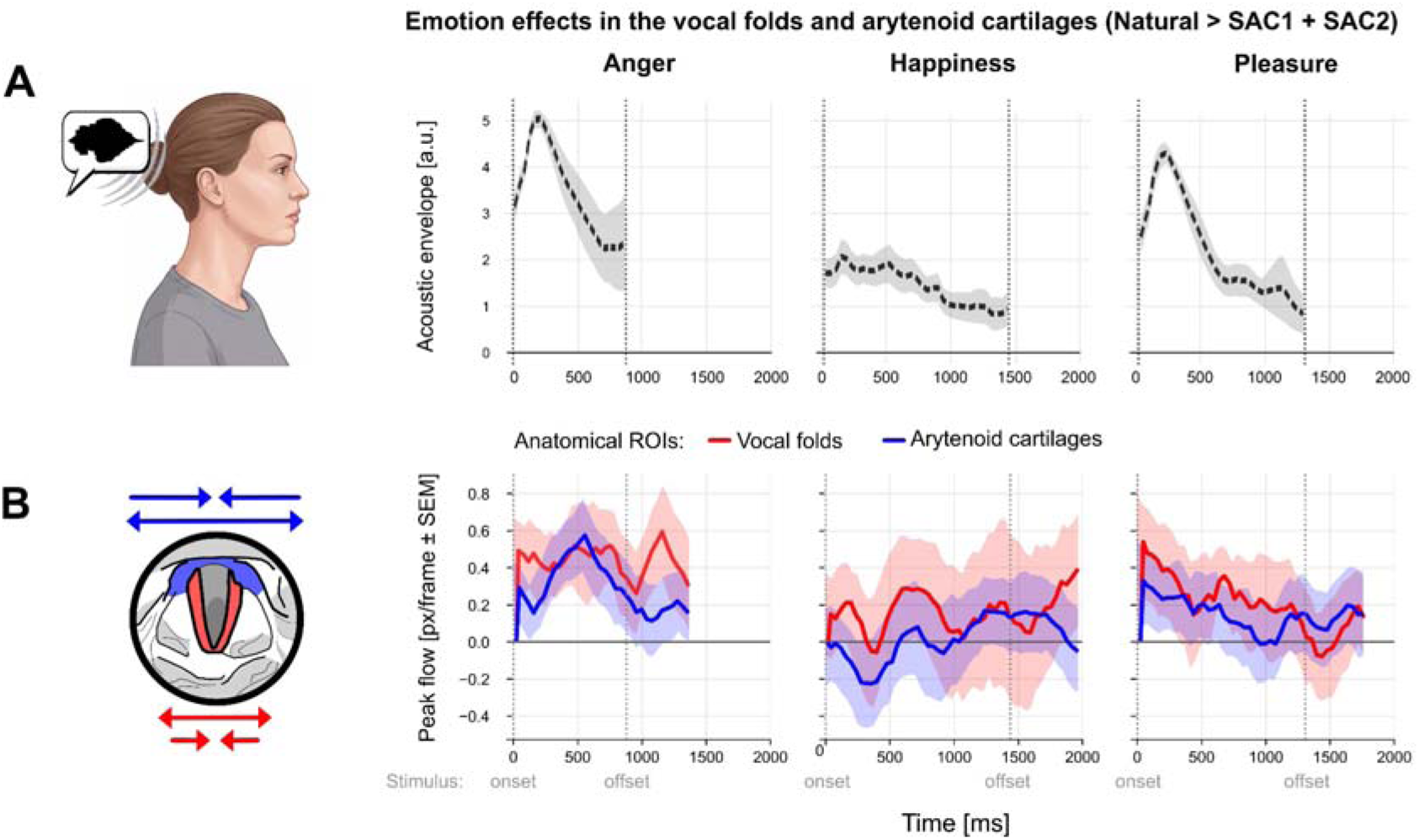
Emotion-specific movements of the vocal folds and arytenoid cartilages. **A,** Acoustic envelopes of natural voices per emotion (dashed line, mean ± SEM). **B,** Natural-minus-control difference in peak optical-flow magnitude (px/frame; data of Model 4b; N=15, mean ± SEM across participants) within each anatomical structure (vocal folds, red; arytenoid cartilages, blue), per emotion; frames without flow in the mask are omitted as in Model 4b; 5-frame smoothing. Stimulus onset and offset is depicted by the grey, vertical dotted lines. Natural voices (40 trials, 10 per Emotion, repeated twice for total *N*_voices_=80) contrasted with their synthetic acoustic controls (SAC; *N*_SAC_=40 trials, 10 per Emotion), per emotion. Average number of trial video frames per participant is 6085, SD=881. X-axis: time [ms]. Neutral, which did not differ between natural voices and controls in either structure, is not shown (table S10). Natural-versus-control contrasts of Model 4b per emotion and structure, Holm-corrected across the eight contrasts (table S10b-c).

To determine whether these movement patterns contained enough information to distinguish emotion categories, we trained classifiers for each type of voice (natural, synthetic acoustic controls 1 & 2). Classification was significant only for natural voices, and emotion category was decoded by the vocal folds, arytenoid cartilages and their combination (permutation: P<0.001 for the vocal folds and the combination, P=0.003 for the arytenoid cartilages; see fig. S2). Average classification accuracy was above chance for pleasure and neutral, at chance for happiness and below chance for anger. These anatomical signatures carry emotional information that generalizes across listeners, and only when the voice is natural. These results therefore indicate that laryngeal movement patterns contain critical information about emotion categories during natural-voice perception.

### Movements scale with interoception

Having characterized the temporal and anatomical responses, we next asked whether their magnitude varied with the listeners’ overall awareness of their own bodily states. We assessed self-reported interoceptive awareness using a standard questionnaire (38). Listeners with higher emotional interoceptive awareness showed greater laryngeal movement overall (χ²(1)=5.09, *P*=0.024). Movement time course differed specifically across the trial with emotion and voice type (χ²(15)=85.42, *P*=7.0 × 10□¹²). The body listening subscale of the questionnaire gave similar results (χ²(15)=42.68, *P*=1.8 × 10□□; see tables S7 and S11). In the data-driven region, the natural-over-control difference was present at all three awareness levels for anger and neutral (*P*≤0.040), at mid and high levels for pleasure, and at none for happiness (mid-level *P*=0.053; table S11), without varying significantly with awareness (table S8). Including by-participant random slopes in the models, only the mid-level anger and neutral and the high-level pleasure contrasts remained significant (table S9). These associations suggest that responses vary with self-reported attention to bodily states, although sample size limits conclusions about individual differences.

### Listening and producing: coinciding movements

The preceding analyses establish that listening to natural emotional voices evokes movements of structures involved in phonation. To test whether these responses can really be named mimicry, we next asked whether they coincide in time with the movements made when the same listener produces the corresponding vocalization. Fourteen participants completed two additional runs in which they heard each natural voice again and then reproduced it with their mouth closed (80 production trials; Fig. 4A). Because participants started to reproduce the voice at its offset, production was taken from the voice offset and compared, in real time, with listening from the voice onset, over the duration of the voice. The endoscopic recordings suggested that mimicry was intermittent, with sharp, brief movements. We therefore asked whether fast listening movements (> 1,000 px/s) coincided with fast production movements (> 4,000 px/s) more often in the participant’s production of the same vocalization than in their productions of the other vocalizations of the same emotion. Production movements are about four times faster than listening movements, and the two thresholds were therefore set by matching the two velocity distributions before testing.

**Fig. 4.**
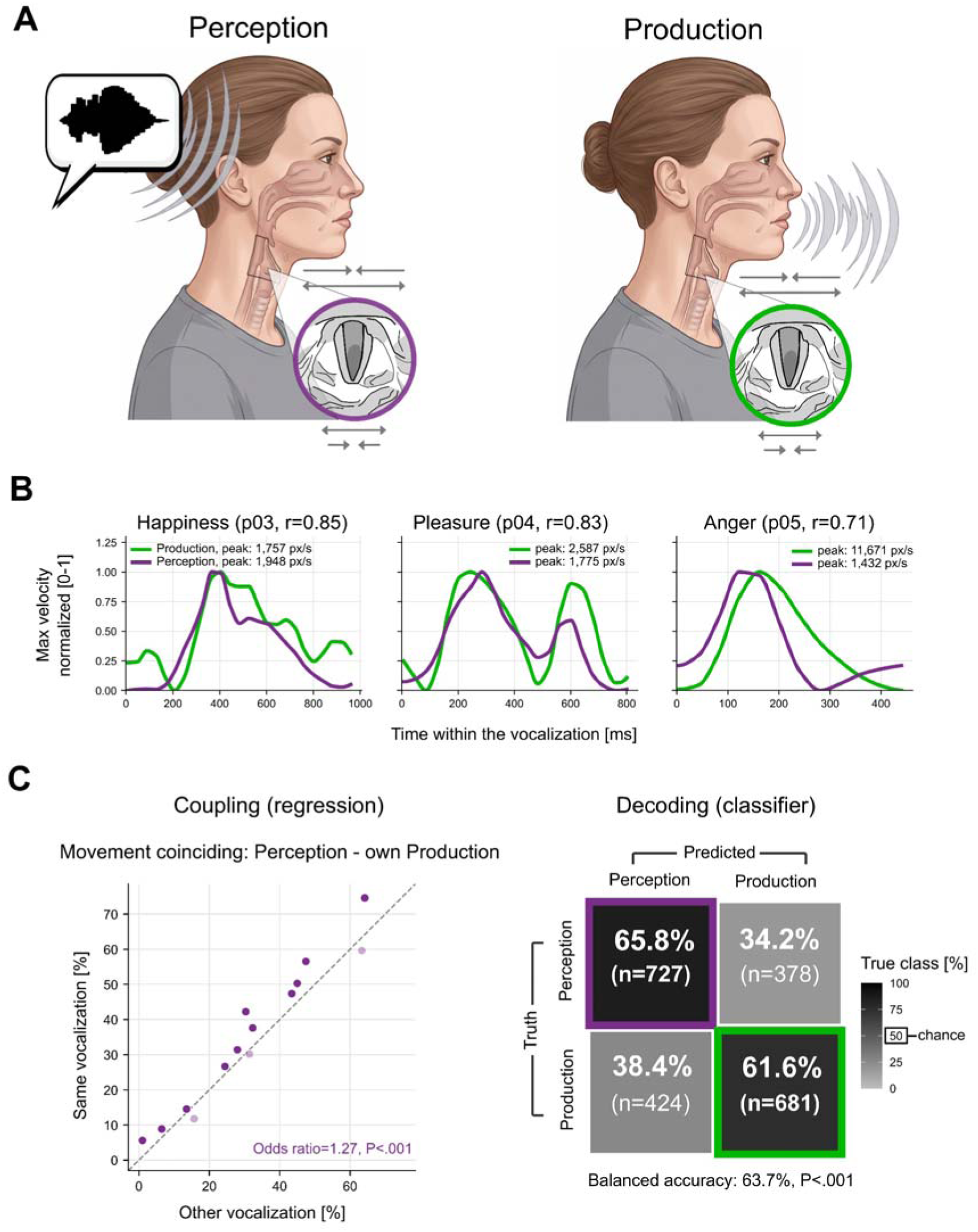
Vocal tract movements and their perception-production relationship, in natural voices. **A,** Illustration of perception and production for each participant (within-participant design). **B,** Example trials (natural voices; anger, happiness and pleasure, three participants): maximum velocity while listening, from the voice onset (purple), overlaid on the same participant’s production of the same vocalization with the mouth closed, from the voice offset (green; mean of the two production runs); each series rescaled to 0–1 (peak velocities in the legends); Gaussian smoothing (σ=1 frame), drawn as a shape-preserving curve through the smoothed values; r, Pearson correlation between the smoothed listening and production series. Examples were taken among the trials with a listening peak > 2,000 px/s in which the participant’s production of the same vocalization fitted listening best of all their productions of that emotion (32 of 173 such trials). **C**, Left, coupling: percentage of fast listening movements (> 1,000 px/s) coinciding (± 40 ms) with a fast movement (> 4,000 px/s) of the participant’s own production of the same vocalization (y) or of the other vocalizations of the same emotion (x); one dot per participant (N=14), natural voices; dashed line, identity. Logistic mixed model: odds ratio=1.27, χ²(1)=17.46, P=2.9 × 10□□. Right, decoding: confusion matrix of a shape-only classifier distinguishing perception from production trials (natural voices; magnitude-normalized time courses), as percentage of the true class and number of trials; framed cells, correct classifications; chance, 50%. Balanced accuracy 63.7%, permutation P<0.001.

Fast listening movements coincided more often with the production of the same vocalization than with the production of other vocalizations (35.5% vs 31.9% of 1,866 listening movements; odds ratio=1.27, 95% CI [1.14, 1.42], χ²(1)=17.46, P=2.9 × 10□□; 11 of 14 participants, Wilcoxon P=0.017; Fig. 4C). In trials with large listening movements, the listening time course could closely follow the listener’s production of the same voice (Fig. 4B). The correspondence held across a range of listening and production thresholds (fig. S3).

We then asked whether this correspondence depended on hearing a natural voice. It did: with the acoustic controls, fast movements did not coincide more often with the participant’s own production of the original vocalization (6 of 14 participants; if anything less often, natural-over-acoustic controls odds ratio=0.74, P=0.005), so that the effect of own production differed significantly between natural voices and controls (own production × voice type, χ²(1)=20.13, P=7.2 × 10□□). Finally, the production of the same vocalization by the other participants matched listening about as well as the listener’s own production (35.5% vs 32.8%, Wilcoxon P=0.76): the correspondence is specific to the vocalization rather than to the individual, and this speaks in favor of the generalizability of the results.

Finally, we asked whether the temporal profiles during listening and production remained distinguishable after normalizing movement magnitude. A classifier given only shape features differentiated the two conditions with a balanced accuracy of 63.7% (permutation *P*<0.001; Fig. 4C, table S12). Perception trials were classified slightly more accurately than production trials (65.8% vs 61.6%, χ²(1)=3.96, *P*=0.047), and production peaked more sharply (peak *d*=−0.44). Together, these analyses show that fast laryngeal movements during listening coincide in time with the movements of producing the same vocalization, only for natural voices, while the overall time course of listening remains distinct from that of overt production. This correspondence supports an interpretation in terms of vocal mimicry.

## Discussion

Listening to natural voices elicited—in all participants—laryngeal movements that were larger than those evoked by synthetic acoustic controls and than the movements of quiet breathing. These movements involved the vocal folds and arytenoid cartilages and carried emotion-specific information shared across listeners. Crucially, these movements coincided in time with the movements made when producing the same vocalizations, but not for acoustic controls, including one preserving the voice’s amplitude envelope. Although they covaried with the acoustic envelope of the perceived voice, they were therefore not a mere response to sound energy. Participants reported no awareness of these responses. Together, these findings support a form of spontaneous vocal tract mimicry during emotional voice perception, through direct observation.

Mimicry, in the sense established for the face, requires more than a motor response to a social signal: the effector recruited during perception must be the one used in production, and the form of the response must correspond, at least partly, to the form of the expression (2, 36); the response should also arise spontaneously rather than intentionally (19). All three conditions are met here. The vocal folds and arytenoid cartilages, the effectors of phonation in the larynx, moved during listening. Their fast movements coincided in time with the movements made when producing the same vocalizations. Participants were passive, instructed not to vocalize and unaware of any movement.

The perception–production correspondence provides the strongest evidence for this interpretation. Laryngeal responses to voices alone could reflect a general motor response to salient sounds. Here, fast movements during listening coincided with those of producing the same vocalization for natural voices, but not for acoustic controls—not even when preserving the timing of the voice’s amplitude. The same structures therefore participate in both tasks, with movements that coincide in time. This correspondence was specific to the vocalization rather than to the listener, as other participants’ productions of the same voice matched as well, consistent with listeners engaging the gesture that the voice requires rather than a personal motor signature. Mimicry was also intermittent, as seen in the endoscopic recordings. However, the normalized profiles remained distinguishable, indicating that listening does not reproduce the full movement pattern of overt vocalization—which is probably an adaptation during our species evolution to optimize resources, although this interpretation remains open. In addition, comparison with closed-mouth production may not capture the full mechanics of the original vocalizations.

The present findings extend previous evidence linking vocal perception to the motor system. Speech modulates the excitability of tongue muscles (25), and perception and production of prosody engage overlapping premotor regions (15, 16). Hearing nonverbal emotional vocalizations such as laughter engages premotor regions that are also active when producing them (39), and motor cortex activity during speech listening is specific to the articulators that produce the heard sounds (40, 41). These studies measured cortical activity, motor excitability or articulators other than the voice source. Our data demonstrate actual movement of laryngeal structures during listening to nonverbal emotional vocalizations. The time course of these responses is emotion-dependent and sustained as the acoustic envelope declines. These movements therefore cannot be described simply as proportional responses to instantaneous sound amplitude, especially since including ten spectro-temporal acoustic features of the stimuli in the models does not alter these results. These observations do not, however, identify the underlying neural pathway or exclude all reflexive and respiratory contributions.

Individual differences in these responses may also help explain how vocal perception relates to bodily awareness. The association with self-reported interoceptive awareness is consistent with evidence linking bodily awareness and interoception to emotion embodiment and to the amplitude of automatic mimicry (42–44). It also fits with the involvement of the insula and medial prefrontal cortex in interoception and vocal emotion processing (16, 17, 45). Listeners who report greater awareness of their bodily states may therefore generate stronger laryngeal responses, experience their consequences differently, or both. The present data cannot distinguish these possibilities: the questionnaire measures self-reported experience, and the associations are correlational. Given the sample size, this relationship requires confirmation in a larger cohort.

One feature sets vocal tract mimicry apart from its facial counterpart. Facial mimicry is visible and can serve an additional signaling, affiliative function in social interactions (36). Laryngeal mimicry cannot because it is hidden in the throat, and silent. The larynx therefore offers a case in which the internal functions of mimicry can be examined independently of its communicative ones. These movements could however serve at least two complementary functions. First, sensory feedback from the larynx might contribute to recognizing the emotion expressed by the speaker. Our previous studies showed that externally applied throat vibrations alter vocal emotion recognition and its neural correlates (30, 31). The present findings identify naturally occurring movements that could contribute to such feedback, but they do not establish that these movements mediate the effects of vibration. A causal test would require selectively perturbing laryngeal responses and measuring the consequences for perception. The quality of the heard voice may matter for the same reason: a dysphonic voice, which a healthy larynx cannot readily mimic, impairs children’s processing of spoken language (46).

A second, complementary possibility is that vocal tract mimicry prepares the listener to respond. In fact, vocal matching occurs in early mother-infant exchanges (47), in which infants imitate the vowels they hear within their first months (48). Similarly, conversational partners can converge in their pronunciation (49). More specifically, listeners adjust the duration, pitch and pitch variability of their speech toward the emotional prosody they hear (50). Our findings suggest that a related motor response may already occur during listening, before any overt reply. This interpretation is consistent with evidence that response planning begins before a conversational partner has finished speaking (51). Gaps between conversational turns average about 200 ms, less than the time needed to plan an utterance, so that planning a reply must overlap with listening (52), and simulating the speaker’s production has been proposed as a way to predict what comes next (53). Hearing a voice may therefore partially engage the laryngeal movements used to produce a similar expression, helping prepare and adjust the tone of a subsequent response. Such preparation could support vocal alignment while remaining flexible enough to accommodate the listener’s communicative goals. Over longer timescales, such covert engagement may also help tune vocal control itself, from infant vocal imitation (48) to phonetic convergence in adults (49). In humans, this control is unusually fine-grained and relies on direct cortical projections to laryngeal motoneurons (33). Testing this hypothesis will require determining whether laryngeal movements during listening predict the acoustic properties of the next vocal response and whether this relationship depends on the intention to reply.

Vocal tract mimicry also raises the question of its evolutionary origins. Rapid, involuntary mimicry of facial expressions is already present in our closest cousins, the great apes: orangutans reproduce a playmate’s open-mouth face within half a second (54), suggesting that automatic mimicry of expressive movements predates humans. The monkey vocal tract is anatomically capable of producing a wide range of speech-like sounds, and what limits vocal flexibility in nonhuman primates is mainly neural control (55), in particular the lack of the direct projections from laryngeal motor cortex to the brainstem laryngeal nuclei found in humans (33). Yet, an orangutan can interestingly adjust its vocal fold vibration to match the pitch of a human model (56), indicating some capacity for laryngeal matching in great apes.

Covert laryngeal mimicry during listening may therefore build on an ancient mechanism for mimicking expressive movements, extended to the larynx as direct cortical control of the voice emerged in the human lineage. Endoscopic recordings in nonhuman primates and in infants could test when, in evolution and in development, listening began to engage the vocal folds.

These findings may also have considerable clinical implications. Vocal emotion recognition is impaired in several conditions, including Parkinson’s disease (57), cerebellar stroke (13) and autism (58). Autism is of particular interest here, since autistic individuals show reduced automatic, but not voluntary, mimicry of emotional facial expressions (59) and altered imitation more generally (60), and their own vocal prosody differs from that of non-autistic speakers (61). Interoceptive awareness, which was associated with the size of laryngeal responses in the present study, is also altered in autism (62). Together, these observations predict weaker or less emotion-specific vocal tract mimicry in autism, a prediction that the present approach now makes directly testable. If laryngeal mimicry contributes to recognition, as blocking studies suggest for the face (20, 21), it could provide a measurable marker of how listeners engage with voices, and a potential target for intervention.

This study has several limitations. First, the sample was small (n=15), because continuous nasal endoscopy is invasive and two of nineteen participants withdrew immediately after the endoscope was inserted; the main effect was well powered, but the individual-difference effects nevertheless require replication in larger cohorts. Second, the synthetic controls were always presented in the third run, after the natural voices. The natural-over-control difference was smaller, although still significant, when only the second natural-voice run was compared with the control run, so repetition effects cannot be fully separated from voice type. Third, endoscopy provides a two-dimensional view of the larynx from above at 25 frames per second; it does not fully capture movements along the viewing axis or faster movements, and it does not measure the activity of the intrinsic laryngeal muscles directly, which is also not feasible in human participants. Fourth, the endoscope and the local anesthetic may have altered laryngeal sensation and behavior, although such effects should apply equally to natural voices and acoustic controls. The same applies to the temporal resolution of the endoscope: higher-resolution endoscopes should be used in the future. Finally, we used nonverbal vocalizations from a single validated set; whether vocal tract mimicry extends to speech, to other voices and to natural conversation remains to be tested. The fact that vocal tract mimicry already happens for very simple nonverbal voices tends, in our opinion, towards conservative results in our study.

Together, these findings show that listening to an emotional voice engages the listener’s own phonatory structures, with movement patterns that are distinct across emotions and coincide with those of vocal production. Vocal tract mimicry thus provides a directly measurable link between hearing a voice and the motor apparatus used to produce it. Because it can be measured directly and continuously, it offers a peripheral readout of vocal simulation in development, in clinical populations and in conversation. Its role in recognizing emotion, preparing a vocal reply, or both can now be tested by relating these movements to perception and subsequent vocal behavior.

## Materials and Methods

### Participants

Nineteen healthy adults participated, and the final sample comprised fifteen (10 female, 5 male; mean age 24.1 ± 5.1 years, range 19–37). Of the four excluded participants, two swallowed too frequently to leave enough usable trials, and two chose to stop the study immediately after the endoscope was inserted. All included participants were right-handed, had normal hearing and normal or corrected-to-normal vision, and reported no history of neurological or psychiatric disorder. Participants were naive to the purpose of the study, gave written informed consent before enrolment and were compensated at a standard rate. The study was approved by the ethics committee of the canton of Geneva (CCER no. 2024-00493) and conducted in accordance with the Declaration of Helsinki. Participants completed the emotional awareness and body listening subscales of the Multidimensional Assessment of Interoceptive Awareness, version 2 (38) after the endoscopic tasks (means 3.73 ± 0.87 and 3.02 ± 1.10 on a 0–5 scale; individual scores are available in the data repository). Participant p01 did not complete the production runs. Sex and gender were self-reported and gender was entered as a covariate in Models 1 and 2 and had no effect (all P>0.50).

For the main natural–control comparison (Model 1), the observed difference corresponded to an effect size of d=0.37 (d=0.25 when comparing only the second natural-voice run with the control run), for which simulation-based power with this design (15 participants, 1,620 trials; 300 simulations from the fitted model) exceeded 0.99. The design had 80% power for effects as small as d≈0.16.

### Stimuli and synthetic acoustic controls

Stimuli were 40 non-verbal emotional vocalizations from the Montreal Affective Voices database (37): ten exemplars each of anger, happiness, pleasure and a neutral expression (duration 0.24–2.6 s; mean 1.19 s). Two positively valenced categories differing in laryngeal involvement, lower for happiness and higher for pleasure, were included to test whether the listener’s vocal tract tracks the phonatory demands of the perceived vocalization rather than its valence alone. Two kinds of synthetic acoustic control were generated from the natural voices. Envelope-matched controls (SAC1) were created by extracting the amplitude envelope with a sliding-window, peak-to-peak method (window=1/50 of signal duration, smoothed) and filling it with pink noise scaled frame by frame to that envelope, which preserves the loudness dynamics of each vocalization while removing all spectral and phonatory content. Spectrum-matched controls (SAC2) were generated by randomly permuting the phase spectrum of each recording’s Fourier transform while retaining its magnitude spectrum, which preserves overall spectral energy while destroying temporal and phase coherence. Each stimulus identity yielded one control type (five envelope-matched and five spectrum-matched controls per emotion); this assignment was fixed for all participants and verified trial by trial against the presentation logfiles. Acoustic properties were characterized with openSMILE (v3.0) using the eGeMAPS feature set (63); frame-level features extracted at 100 Hz were averaged over four consecutive 10-ms windows to match the video frame rate. Ten trial-level descriptors served as acoustic covariates (table S3).

### Endoscopic recording and procedure

Recordings took place at the Phoniatrics Unit of the Department of Otolaryngology, Geneva University Hospitals. Participants sat in an adjustable examination chair. After a local anesthetic and decongestant spray (oxybuprocaine 0.5% and xylometazoline 0.05%) and a standard one-minute delay, a clinician introduced a flexible nasal endoscope through one nostril. The view of the vocal folds, arytenoid cartilages, epiglottis and posterior pharyngeal wall was recorded continuously at 25 frames per second (40-ms resolution; 1,920 × 1,080 pixels; EndoSTROBE PL Spectar, XION GmbH), with a synchronous audio channel for alignment with stimulus presentation. In the perception task, participants listened to the 40 natural voices in each of two runs (runs 1 and 2; pseudorandom order) and to the 40 synthetic controls (20 SAC1 and 20 SAC2) in a third run, through loudspeakers placed in front of them, while fixating a cross. They were instructed to listen attentively and not to produce any vocal response, and never saw their own vocal tract during the experiment. Each trial was triggered by the experimenter at the end of the respiratory cycle, while monitoring a live view of the endoscope, to ensure comparable starting states and to minimize swallowing artefacts. In two production runs (runs 4 and 5), participants listened to each natural voice again and reproduced it with the mouth closed, so that mouth opening did not contribute differently to vocal tract dynamics than during listening. Each run lasted about 5 min, and the session with the endoscope about 45 min. At its end, participants answered two yes/no questions: “Did you feel any movement in your vocal tract during the Perception task (Runs 1-3)?” and “Did you voluntarily try to move your vocal tract during the Perception task (Runs 1-3)?”. All participants answered “no” to both, so no statistics were computed.

### Movement quantification

Vocal tract movements were extracted with the open-source vtm-toolbox (v1.0.6) (64) in MATLAB (R2022a or later; Image Processing and Computer Vision Toolboxes), identically for both tasks. Recordings were segmented into trial videos from stimulus onset to twice the stimulus duration, using onset times from Psychtoolbox-3 (65) logfiles, and a fixed field of view (1,467 × 1,077 pixels) excluding the endoscope edges was applied. Movement was quantified in two ways. First, up to 25,000 markers on a regular grid were tracked across consecutive frames (median 20,540 per frame); the displacement of each marker multiplied by the frame rate gives its velocity (pixels/s), and the maximum velocity of the fast-moving markers in each frame was the dependent variable of Models 1–3. No velocity can be estimated in the first frame of a trial, during tracker initialization (value set to zero); the first estimate is at frame 2 (80 ms). Second, dense optical flow (Lucas–Kanade; noise threshold 0.005) gave a per-pixel flow magnitude (pixels per frame), whose maximum within a region of interest was the dependent variable of Models 4 and 4b. Figures 2b, 3b and 4b plot the analysed signals themselves (point-tracking velocity, or flow magnitude for Fig. 3b), with no further transformation than stated in their legends. Two spatial approaches localized the effect. A data-driven region was derived for each participant from the other 14 participants (leave-one-out), as the pixels with the most consistent natural-over-control flow difference. Anatomically constrained regions were obtained by manually delineating the vocal folds and arytenoid cartilages on a reference frame per session and registering each trial to a common template through a similarity transform based on five landmarks (anterior commissure, both vocal-fold lateral ends and both arytenoid centers; about 9,000 landmarks in total); trials too occluded to place landmarks, or in which the tracker lost its points in every frame, were excluded (8.1 ± 4.1 trials per participant). In the production runs, each trial started with the playback of the voice, and participants reproduced it from around its offset; production was therefore taken from the voice offset over the duration of the voice. Before each perception run, a segment without sound starting at the end of an exhalation (the trial trigger criterion) was cut from the recording and processed identically (respiration baseline; first 2.6 s); segments with endoscope repositioning or other artefacts on visual inspection were excluded (11 participants retained). For the respiration and perception–production analyses, velocity was used without the outlier rule below: frames in which the tracker lost its points were treated as missing; frames at which the tracker replenished its points, which carry the movement accumulated since its previous refresh, were divided by the number of frames since that refresh (for perception and respiration; the production exports carry no refresh information); and frames 1, 5, 11 and 18 (tracker reference and scheduled refreshes) were omitted. One participant’s recordings were acquired at 30 frames/s and were resampled to 25 frames/s, with velocities scaled accordingly. Frames exceeding each participant’s median plus three median absolute deviations were excluded before modeling (for Model 1, the same rule was applied to trial maxima). Full details are given in the Supplementary Materials.

### Statistical analysis

Analyses were run in R (v4.2.0) (66) with lme4 (v1.1-37) (67), lmerTest, car, emmeans, MuMIn and tidyverse. Fixed effects of linear mixed-effects models were assessed with type II Wald χ² tests; effect sizes (Cohen’s d) were computed by dividing estimated marginal mean contrasts by the model residual standard deviation, and marginal and conditional R² were computed with MuMIn. Post hoc comparisons were Bonferroni-corrected unless stated otherwise, and α=0.05. All models included random intercepts for participant and trial. Model 1 (trial level) tested the natural-versus-control difference in maximum movement velocity together with emotion, gender, age and the two interoception subscales, and was refitted with the ten acoustic covariates (Model 1b). Model 2 (frame level) captured the temporal profile with a fifth-degree orthogonal polynomial of frame within trial, chosen after comparing degrees 2–8, without and with interoception. Model 3 related frame-level movement velocity to the stimulus loudness envelope (eGeMAPS ‘Loudness_sma3’, matched to the same video frame), together with voice type, emotion, interoception and the acoustic covariates. Model 4 refitted this structure to flow magnitude within the data-driven region, with glottal aperture as an additional covariate, and Model 4b compared flow magnitude between the vocal folds and the arytenoid cartilages. For the respiration baseline, the rate of frames above 1,000, 2,000 and 3,000 px/s per second in the first 2.6 s was compared, per participant, between natural voices, acoustic controls and respiration with paired Wilcoxon signed-rank tests. For perception–production coupling (n=14), each fast listening movement (> 1,000 px/s) was scored as coinciding or not (± 1 frame) with a fast production movement (> 4,000 px/s) in the participant’s production of the same vocalization (in either of the two production runs) and in each of their productions of the other vocalizations of the same emotion, aligned to the offset of those vocalizations and resampled to the duration of the listened vocalization. Coincidence was modelled with a logistic mixed model (own versus other production; random intercepts for participant and listening movement) for natural voices, and with voice type as a moderator (acoustic controls compared with the production of their original voice). The two thresholds were fixed before testing by matching the velocity distributions of listening and production; a grid of four listening by five production thresholds is reported as a sensitivity analysis (fig. S3), and the production of the same vocalization by the other participants was tested in the same way. As a sensitivity analysis, Models 1–4b were refitted with by-participant random slopes for their within-participant factors of interest and compared with the reported models by likelihood-ratio test (table S9). Model formulas are given in the Supplementary Materials. For decoding, emotion category (natural voices and each control type separately) and perception versus production (natural voices; production restricted to its window of vocal activity and resampled to the perception trial, Supplementary Materials; magnitude-normalized time courses from frame 2 onward) were classified from single-trial kinematic features with elastic-net logistic regression (glmnet (68); α=0.5), using leave-one-participant-out cross-validation and balanced accuracy; significance was assessed against 1,000 within-participant label permutations of the full pipeline. AI-assisted technology (Claude, Anthropic; Opus model family) was used to help write and debug the analysis scripts and to edit the text; all code was reviewed and run by the authors, and all results were checked against the analysis outputs.

### Statistics and reproducibility

No statistical method was used to predetermine sample size. Exclusions of participants, trials and frames followed the predefined criteria described above. Stimulus order was pseudorandomized within runs; the synthetic controls were always presented in the third run. Data acquisition was not blind to task (Perception; Production) but it was to emotional conditions, while movement quantification was fully automated. Mixed-model tests are two-sided Wald χ² tests, Wilcoxon signed-rank tests are two-sided, and permutation tests are one-sided (decoding above chance). The perception results were obtained in 15 participants and the production–perception results in 14; the experiment was not repeated in an independent sample.

## Acknowledgments

The authors thank Prof. Patrik Vuilleumier and Prof. David Sander for their important insights into this work, and Emma Stiennon for her help in improving the endoscopic analysis pipeline and illustrations. We extend our thanks to artist Julie Sémoroz for very early discussions on body–perception associations and to all the participants. The authors used Claude (Anthropic), to help verify analysis code before it was made openly available, and also to improve syntax in the manuscript text. The authors reviewed and verified all suggestions and take full responsibility for the content.

## Funding

Endoscope acquisitions took place during research practice at Geneva University Hospitals (I.L.) and did not require any funding. Participants’ financial compensation were funded by the Swiss National Science Foundation (grant number 10531C_189397/DG-LC).

## Author contributions

L.C. designed and programmed the experiments. L.C., M.M., G.S., R.M. and I.L. conducted the experiments. L.C. developed the analysis pipelines, analyzed the data, created the figures and wrote the first draft of the manuscript. L.C., M.F., M.M., D.H., G.S., R.M., S.K., I.L. and D.G. edited and reviewed the manuscript. D.G. supervised the study.

## Competing interests

The authors declare no competing interests.

## Data and materials availability

The raw endoscopic data, stimuli, logfiles, frame-level outputs and final model outputs that support the findings of this study are available on the FAIR-compliant, CoreTrustSeal-certified Yareta repository at https://doi.org/10.26037/yareta:t4744uahbfbv3mutohwp7ypity and https://doi.org/10.26037/yareta:nnjj7aaoubakpfmjda7thoqydi. Movie S1 is also available at https://doi.org/10.26037/yareta:wcxzxkzgmbfirje6sw43tmddva.

The endoscopic segmentation and analysis pipeline (vtm-toolbox, v1.0.6) is available at https://github.com/LeoCeravolo/vtm-toolbox and archived at Zenodo (https://doi.org/10.5281/zenodo.23912539) (60). The R code for all statistical models and decoding analyses, and the Python code for the figure panels and Source Data, is available at the Yareta links above.

## Supplementary Materials

*This PDF file includes:*

Materials and Methods

Figs. S1 to S3

Tables S1 to S12

Legend for movie S1

References (63–68)

*Other Supplementary Material for this manuscript includes the following:*

Movie S1

## Notes

https://github.com/LeoCeravolo/vtm-toolbox

https://doi.org/10.26037/yareta:t4744uahbfbv3mutohwp7ypity

https://doi.org/10.26037/yareta:nnjj7aaoubakpfmjda7thoqydi

### Competing Interest Statement

The authors have declared no competing interest.

