## Supplementary material for "Silent vocal tract mimicry during emotional voice perception"

*Corresponding author. Email: leonardo.ceravolo@unige.ch


*This PDF file includes:*

Materials and Methods

Figs. S1 to S3

Tables S1 to S12

Legend for movie S1

References (63–68)

*Other Supplementary Material for this manuscript includes the following:*

Movie S1

### Materials and Methods

#### Vocal tract dynamics: full pipeline description

Vocal tract dynamics were extracted from the endoscopic recordings using the open-source analysis toolbox (vtm-toolbox, v1.0.6 (64); https://github.com/LeoCeravolo/vtm-toolbox), implemented in MATLAB (R2022a or later; The MathWorks Inc., Natick, MA, USA) with the Image Processing (v11.5) and Computer Vision (v10.2) Toolboxes. Both tasks underwent identical analyses.

**(1) Video segmentation.** Raw endoscopic recordings were segmented into individual trial videos using stimulus onset times from Psychtoolbox logfiles (Psychtoolbox v3; (65)). Each trial segment spanned from stimulus onset to twice the stimulus duration, capturing both stimulus-locked and post-stimulus responses. Segmentation used FFmpeg with frame-accurate seeking.

**(2) Field of view definition.** A fixed rectangular field of view was applied to all frames (left=226, top=3, width=1467, height=1077 pixels in the original $1920 \times 1080$ image space), encompassing the visible vocal tract while excluding endoscope frame edges. The vocal folds and arytenoid cartilages were observed consistently in all participants, whereas the epiglottis could not be, owing to anatomical variation.

**(3) Frame flipping.** For participants recorded after a protocol update introducing a camera orientation change, frames were vertically flipped prior to optical flow computation to maintain consistent anatomical orientation.

**(4) Motion quantification.** Frame-level motion was quantified in two ways. (a) Marker tracking: up to 25,000 markers on a regular grid were tracked across consecutive frames (median: 20,540 markers per frame in our $N=15$ sample); each marker’s displacement multiplied by the frame rate (25 fps) gives its velocity in pixels/second [px/s], and the maximum velocity of the fast-moving markers in each frame (MaxVelocity) is the dependent variable of Models 1-3. No velocity is estimated in the first frame of a trial (tracker initialization; value set to zero); the first estimate is at frame 2 (80 ms). (b) Dense optical flow: the Lucas-Kanade algorithm (*opticalFlowLK*, MATLAB Computer Vision Toolbox; noise threshold=0.005) was applied to consecutive grayscale frame pairs, giving a per-pixel flow vector ($Vx$, $Vy$) and magnitude $M=\sqrt{(Vx^2 + Vy^2)}$ in pixels/frame; the maximum of $M$ within a region of interest is the dependent variable of Models 4 and 4b. Because dense flow is spatially denser but computationally heavier, it was used only for models restricted to smaller regions of interest, not for the full video frame. Figures 2b, 3b and 4b plot these analysed signals themselves (MaxVelocity, or the maximum flow magnitude within the anatomical masks for Fig. 3b), with no transformation other than those stated in their legends.

**(5) Glottal ratio covariate.** To control for frame-by-frame variation in camera distance and glottal aperture, a glottal ratio covariate was computed as the proportion of pixels in the first frame of each trial falling below an automatically determined luminance threshold. The threshold was selected per participant and run by identifying the value maximizing non-zero glottal ratio values across trials (tested range 20–120 in steps of 5). The ratio of pixels below threshold to total pixels in the first frame served as a trial-wise covariate in Model 4.

**(6) Leave-one-out spatial region.** To identify the pixels showing the most consistent natural-over-control flow difference at the group level, a data-driven leave-one-out spatial mask was derived. For each participant, the mask was constructed from the remaining N-1 participants: per emotion category, per-trial average magnitude maps were averaged separately for natural and control conditions; the natural-minus-control difference map (negative values zeroed) was Gaussian-smoothed ($\sigma=1$ pixel); and the four emotion-specific difference maps were averaged into a single combined map. Pixels exceeding a conservative threshold of 0.0015 constituted the mask. Frame-level flow magnitude was re-extracted within it, yielding a spatially constrained kinematic signal per frame, trial and participant. This step could not be applied to the production task, which involves natural voices only.

**(7) Anatomically constrained regions.** For each participant and perception run (45 sessions), a representative endoscopic frame was selected interactively, choosing the clearest view of vocal tract anatomy. Two regions were manually delineated, the vocal folds and the arytenoid cartilages. The epiglottis was initially delineated but excluded from analysis owing to limited visibility, or complete absence from the field of view, across participants. Five anatomical landmarks were identified per session reference frame: the anterior commissure of the vocal folds, the left and right vocal fold lateral ends, and the left and right arytenoid centers. A similarity transform (translation, rotation, uniform scaling; *fitgeotrans*, MATLAB Image Processing Toolbox) was estimated by mapping each session’s coordinate space onto a common reference template, chosen as the participant with the most stable and symmetric endoscopic view. For each trial, five additional landmarks were clicked on that trial’s own video frame, yielding a trial-specific similarity transform relative to the run reference frame (9,000 landmarks in total across participants and trials). Trials in which: a) the view was too occluded to identify landmarks reliably; b) the tracker lost its points—or they were unavailable—in every frame, were excluded (mean excluded trials per participant: $8.1 \pm 4.1$). Per-frame optical flow maps were saved as three-dimensional arrays [roiH × roiW × nFrames] per trial (1,760 trials), warped to the run reference space, and peak flow magnitude was extracted within each anatomical mask per frame for Model 4b. This step was not conducted for the production analysis, where vocal tract dynamics were very large, as expected during production, and landmarks could not be placed reliably.

(8) Production alignment. A production trial started with the playback of the voice to be reproduced (during which listeners sometimes mimicked spontaneously), and participants reproduced the voice, mouth closed, from around its offset. For the perception–production analyses, production was therefore taken from the voice offset over the duration of the voice (in real time, without stretching or binning), and compared with listening from the voice onset over the same duration. The velocity-threshold window detection that defines the production series of the perception–production decoding dataset (1,000 px/s, runs ≥ 5 frames, ±3 frames; see Perception-Production decoding) captures the playback part as well (≈3.3 times the voice duration) and was therefore not used for the coupling analysis.

(9) Respiration baseline. Before each perception run, a segment without sound starting at the end of an exhalation (the trial trigger criterion) was cut from the endoscopic recording and processed with the same toolbox version and settings as the trials (vtm-toolbox, VTM_silence.m; frame 1 = tracker reference); its first 2.6 s (65 frames) were used. After visual inspection, segments with endoscope repositioning (one participant, all runs), palate or epiglottis movement (one run), endoscope contact with the pharyngeal wall producing pulsation at ~60–70 beats per minute (one participant), or a single short segment with extreme values (one participant) were excluded, leaving 11 participants.

(10) Tracker refreshes, tracker losses and frame rate. The point tracker replenishes its points at scheduled frames (5, 11, 18, then every 8th frame) and whenever more than 30% of points are lost; the velocity of a refresh frame reflects the displacement accumulated since the previous refresh (ratio to the velocity of the frames in between: 1.0, 1.46, 1.79, 2.08, 2.32,

2.58 and 2.75 for intervals of 2–8 frames). For the respiration and perception–production analyses, refresh frames were divided by the number of frames since the previous refresh (perception and respiration exports; the production exports carry no point counts), frames 1, 5, 11 and 18 were omitted, and frames in which the tracker lost every point (velocity 0) were treated as missing. Movement-triggered refreshes were not more frequent during natural voices than during controls or respiration (2.06, 2.38 and 2.59 per second). One participant (p08) was recorded at 30 frames/s; their series were resampled onto the 25 frames/s grid by linear interpolation in real time, and velocities multiplied by 30/25.

**Outlier exclusion.** Frames whose value exceeded the participant’s median + 3 × median absolute deviation, computed across all of that participant’s frames, were excluded before modeling; for the trial-level Model 1, the same rule was applied to trial maxima. This rule removes the largest, fastest movements preferentially for natural voices (12.0% of natural vs 6.9% of control frames); it was therefore not applied to the respiration and perception–production analyses, which concern exactly these movements.

All frame-level outputs are available through the permanent link provided in the data availability statement.

#### Statistical analyses

All analyses were conducted in R (v4.2.0; (66)) using *lme4* (v1.1-37 (67)), *lmerTest* (v3.1-3), *car* (v3.1-3), *emmeans* (v1.10.6), *MuMIn* (v1.48.4) and *tidyverse* (v2.0.0). Type II Wald chi-square tests (car >> Anova) were used to assess fixed effects in all linear mixed-effects models. Effect sizes were computed as Cohen’s $d$ by dividing estimated marginal mean contrasts by the model’s residual standard deviation. Marginal ($R^2m$) and conditional ($R^2c$) coefficients of determination were obtained via *MuMIn* >> r.squaredGLMM. Post-hoc pairwise comparisons used *emmeans* with Bonferroni correction unless otherwise stated. The significance threshold was $\alpha=0.05$ throughout.

Four model families were fitted, described below, followed by the respiration baseline and the perception–production coupling analyses. All included random intercepts for Participant and Trial (or Trial ID for frame-level data) to account for the repeated-measures structure. As a sensitivity analysis, each model was refitted with by-participant random slopes for its within-participant factors of interest (voice type in all models, loudness in Models 3 and 4, and voice type × region in Model 4b) and compared with the reported model by likelihood-ratio test (table S9). The slopes improved fit in every model and left all conclusions of Models 1, 2 and 3 unchanged. In Model 4, the voice-type effect was attenuated but remained significant ($\chi^2(1)=4.49$, $p=.034$), and in Model 4b only the emotion-dependent effect survived (voice type × emotion × region, $\chi^2(3)=39.4$, $p=1.4\times10^{-8}$). Gender and Age were included as fixed-effect covariates in models 1 and 2; being not significant in these core models (all $p>0.50$), they were not included in the remaining models and are not discussed further.

##### ***Model Family 1: existence of listening-related vocal tract movements (trial-level)***

A trial-level model was fitted to point-tracked maximum movement velocity (MaxVelocity, [px/s]) across all video frames within each trial. The primary model (*model1*; table S1) included fixed effects of Emotion (anger, happiness, neutral, pleasure), Voice type (natural vs. synthetic acoustic controls SAC1 & SAC2), Gender, Age, emotional awareness (MAIA_EmoAware), body listening (MAIA_BodyListening), and the two-way interactions Emotion * Voice type, Voice type * MAIA_EmoAware and Voice type * MAIA_BodyListening, with random intercepts for Participant and Trial ID. The Voice type contrast (natural > synthetic acoustic controls) was the primary hypothesis test, with Bonferroni-corrected post-hoc comparisons per Emotion level. To assess acoustic robustness, an extended model (*model1b*; table S1) added ten eGeMAPS acoustic covariates (63) as fixed effects (table S1 & 3), selected as those best characterizing our stimuli: F3 frequency mean and normalized standard deviation, alpha ratio for voiced and unvoiced segments, Hammarberg index for voiced and unvoiced segments, spectral slope 500–1500 Hz for voiced segments (mean and normalized SD), unvoiced spectral slope 500–1500 Hz, and mean voiced segment length.

model1:

```
MaxVelocity ~ Emotion + Voice type + Gender + Age + MAIA_EmoAware + MAIA_BodyListening +
Emotion:Voice type + Voice type:MAIA_EmoAware + Voice type:MAIA_BodyListening +
(1|Participant) + (1|Trial)
```

model1b: as above + the ten eGeMAPS trial-level covariates of table S3

##### ***Model Family 2: temporal dynamics (frame-level)***

Frame-level models were fitted to point-tracked maximum movement velocity at each video frame within each trial. Frame within trial was zero-indexed within each Participant × Run × Trial combination. A fifth-degree orthogonal polynomial of frame within trial was included to capture the non-linear temporal trajectory, following degree selection across degrees 2–8. The base model (*model2_base*; table S7) included Emotion * Voice type * poly(Video frames, 5) as fixed effects, plus Gender and Age, with random intercepts for Participant and Trial ID. The extended model (*model2_extended*; tables S7 and S11) additionally incorporated four-way interactions between Emotion, Voice type, the polynomial time terms and each interoception subscale, to test whether interoceptive awareness modulates the temporal profile of the response. This extended model was kept for the results of the manuscript.

```
model2_base:
MaxVelocity ~ Emotion * Voice type * poly(Video frames, 5) + Gender + Age +
(1|Participant) + (1|TrialID)

model2_extended adds: Voice type:MAIA_EmoAware + Voice type:MAIA_BodyListening +
Emotion:Voice type:MAIA_* + Emotion:Voice type:poly(Video frames, 5):MAIA
```

**Polynomial degree selection.** Models with degrees 2–8 were fitted (REML=FALSE) with Emotion × Voice type × poly(Video frames, d) as fixed effects and random intercepts for Participant and Trial ID. AIC and BIC decreased at every step and did not reach a minimum (AIC, 1,258,000 at degree 2 to 1,252,195 at degree 8; BIC, 1,258,292 to 1,252,939), as is expected with this many frames. The gain per added degree was roughly constant up to degree 6 ($\Delta AIC \approx -1{,}000$ per degree from degree 3 to 6) and smaller afterwards (−858 for degree 7, −726 for degree 8). We therefore fixed degree 5 as a compromise between fit and parsimony.

##### ***Model Family 3: encoding of the acoustic profile (frame-level)***

To test whether frame-level vocal tract dynamics encode the acoustic energy of the perceived stimulus, an encoding model was fitted to frame-level point-tracked maximum movement velocity. The stimulus loudness envelope, the ‘Loudness_sma3’ low-level descriptor from the eGeMAPS feature set and downsampled to 25 fps by averaging four consecutive 10 ms windows per video frame, was entered as a continuous fixed-effect predictor, allowing examination of within-trial coupling between the perceived auditory signal and the motor response of the vocal tract. Loudness is therefore the envelope of the stimulus that was heard by the participants, at the same video frame as measured movement velocity. The encoding model (*model3_encoding*; table S4) included Loudness, Voice type, Emotion and poly(videoFrame, 5), all two- and three-way interactions between Loudness, Voice type and Emotion, and the same ten trial-level acoustic covariates as *model1b*. The full model (*model3_encoding_acoustics*; table S4) additionally incorporated each interoception subscale and the corresponding higher-order interaction structure. This model accounts for potential collinearity between loudness and the other acoustic features and is the one reported in the manuscript for this family.

```
model3_encoding_acoustics:
MaxVelocity ~ Loudness * Voice type * Emotion * MAIA_EmoAware +
Loudness * Voice type * Emotion * MAIA_BodyListening + poly(videoFrame, 5) +
<ten eGeMAPS covariates> + (1|Participant) + (1|TrialID)
```

##### ***Model Family 4: data-driven spatial region (frame-level)***

To assess whether the effects were spatially localized within the endoscopic field, the full encoding structure was refitted to frame-level flow magnitude extracted within the leave-one-out spatial mask. This model (*model4_encoding_acoustics_ROI_scaled*; table S8) used the same predictor structure as *model3_encoding_acoustics*, adding the glottal ratio as a fixed-effect covariate to control for trial-by-trial variation in camera distance and glottal aperture, with random intercepts for Participant and Trial ID. The dependent variable was the maximum dense optical flow magnitude [px/frame] within the leave-one-out mask at each frame. Post-hoc contrasts for the four-way Loudness * Voice type * Emotion * MAIA_EmoAware interaction were evaluated with *emmeans* at three representative levels of emotional awareness (mean-1SD, mean, mean+1SD, respectively: low 2.72, mid 3.64, high 4.55), with Loudness set to low and high values and body listening fixed at its sample mean.

##### ***Model Family 4b: anatomically constrained regions (frame-level)***

To test whether the effects were differentially expressed across the primary phonatory structures, per-frame optical flow maps were re-extracted from the original trial videos and saved as three-dimensional arrays per trial (1,760 trials). This approach was motivated by these smaller regions needing more dense movement tracking than the grid of 25,000 markers in the previous full endoscopic frame models could offer. For each trial, frames were warped into the run-specific reference space using the trial-level similarity transform (step 7 above), and mean and peak optical flow magnitude were extracted within each registered anatomical mask (vocal folds and arytenoid cartilages) at every frame. Trials with fewer than 10 unique frames after artifact removal were excluded. The resulting dataset was submitted to a linear mixed-effects model (*model4b*; table S10) including Voice type, region (vocal folds, arytenoid), Emotion, Loudness and their interactions, together with Frame * Voice type * region, the two interoception subscales and their interactions with Voice type and region. The dependent variable was peak optical flow magnitude, namely the per-frame maximum within the registered mask at each frame, distinct from the whole-field movement velocity used in the other models. Because the difference between the two regions varied strongly across participants, the model was also fitted with by-participant random slopes for voice type, region and their interaction; only the effects that survive this structure are interpreted in the main text (table S9).

model 4b:

MaxFlow_ROI ~ Loudness * Voice type * Emotion * ROI + videoFrame * Voice type * ROI +

MAIA_EmoAware + MAIA_BodyListening + Voice type:MAIA_EmoAware + ROI:MAIA_EmoAware + (1|Participant) + (1|TrialID)

##### ***Respiration baseline (event rates)***

For each participant, the frames whose point-tracking velocity exceeded 1,000, 2,000 and 3,000 px/s were counted in frames 2–65 (2.6 s) of every trial and every respiration segment and expressed per second; tracker-lost frames were missing, refresh frames were analysed as exported, excluded, or divided by the frames since the previous refresh (reported version).

Natural voices, acoustic controls and respiration were compared with paired Wilcoxon signed-rank tests across participants (script 08; fig. S1).

##### ***Perception–production coupling (event level)***

Listening was taken from the voice onset, production from the voice offset, both over the duration of the voice (step 8). A listening frame above 1,000 px/s defined a listening movement; it was scored as a hit when a production frame above 4,000 px/s fell within ±1 frame (±40 ms) in the participant’s production of the same vocalization (an event in either production run counts) or, separately, in each of their productions of the other vocalizations of the same emotion (aligned to their own offset and linearly resampled to the duration of the listened vocalization). Thresholds were fixed by matching the velocity distributions of the two tasks (listening median 316 and 90th percentile 830 px/s; production 1,290 and 4,490 px/s; production ≈ 4 × listening). The hit (0/1) of every listening movement × production pair was modelled with a binomial mixed model, glmer(hit ~ own + (1|Participant) + (1|listening movement)), for natural voices, and with own × voice type for natural voices and acoustic controls (controls compared with the production of their original voice). Per participant, the share of listening movements coinciding with own vs other productions was compared with Wilcoxon signed-rank tests, and the same comparison was made against the other participants’ productions of the same vocalization. A 4 × 5 grid of listening (1,000–3,000 px/s) and production (2,000–10,000 px/s) thresholds is the sensitivity analysis (fig. S3). Example trials (Fig. 4b) were selected among natural trials with a listening peak above 2,000 px/s in which the correlation (3-frame smoothing) between listening and own production of the same vocalization was the highest of all of the participant’s productions of that emotion (script 09).

#### Decoding analysis

To complement the encoding models above, a multivariate decoding approach tested whether the kinematic profile of listening to an emotional vocalization could: 1) distinguish between emotion categories for each voice type separately; 2) be distinguished from that of producing it, independent of movement magnitude.

#### Emotion decoding by voice type

To assess whether the emotion-specific kinematic signatures identified above (Model 4b) generalize across participants, a complementary decoding approach tested whether the emotion category of a trial (anger, happiness, neutral, pleasure) could be classified from single-trial laryngeal kinematics, separately for natural voices and each synthetic acoustic control type (SAC1, SAC2).

**Feature extraction.** For each trial and anatomical region (vocal folds, arytenoid), the frame-level peak flow magnitude series was summarized as a fixed-length feature vector: peak value, its latency (proportion of trial duration), duration-normalized area under the curve, mean flow magnitude, and the coefficients of a degree-5 orthogonal polynomial fit to the flow magnitude series over normalized ([0,1]) trial time, capturing temporal shape independently of trial duration. Trial duration itself was excluded as a predictor, as stimulus duration differs systematically by emotion category and is matched between natural and synthetic acoustic control trials, making it a non-informative confound rather than a kinematic feature. Three feature sets were compared: vocal folds only (10 features), arytenoid only (10 features), and both regions combined (20 features).

**Classification and cross-validation.** Emotion category was decoded using regularized multinomial logistic regression (elastic net penalty, $\alpha=0.5$; *glmnet*, v4.1-8 (68)), with the regularization parameter selected by nested 5-fold cross-validation within each training fold. Model validation used leave-one-participant-out (LOPO) cross-validation: for each of 15 iterations, one participant's trials were held out entirely, the classifier was trained on the remaining participants, and predictions were generated for the held-out participant, so that no participant's data informed their own classification. Features were centered and scaled using training-fold statistics only. Classification performance was quantified as balanced accuracy (mean per-class recall), which is robust to class imbalance and equals 0.25 for an uninformative four-class classifier. This procedure was run separately for natural voices (1173 trials) and for each synthetic acoustic control type (SAC1, envelope-matched, 260 trials; SAC2, spectrum-matched, 206 trials).

**Permutation testing.** Because balanced accuracy under LOPO cross-validation with a regularized classifier is not guaranteed to equal its nominal value under the null, statistical significance was assessed by permutation. Emotion labels were shuffled within participant (preserving each participant's per-emotion trial counts) and the full LOPO pipeline was rerun on the shuffled labels; this was repeated 1000 times per condition to build an empirical null distribution of balanced accuracy. Empirical $p$-values were computed as the proportion of permuted balanced accuracies meeting or exceeding the observed value, plus one, divided by the number of permutations plus one (one-sided, testing whether decoding exceeded chance).

#### Perception-Production decoding

**Dataset**. The analysis used the temporally-matched, outlier-cleaned perception-production dataset (N=14 participants; p01 excluded due to the absence of production runs), restricted to natural-voice trials. For each trial, this dataset pairs the frame-level perception movement velocity series with the matched, resampled production movement velocity series from the same participant, speaker, and emotion (production restricted to its window of vocal activity, detected by thresholding movement velocity at 1,000 px/s with runs of at least five frames padded by three frames, then bin-averaged to the same number of frames as its paired perception trial). Frame 1 (the tracker reference: 0 in every perception trial, not in the resampled production series) was removed. Trials with fewer than seven frames after this matching were excluded as insufficient for the polynomial fit described below (13 of 1118 trials), leaving 1105 perception trials and 1105 corresponding production trials (2210 observations in total).

**Magnitude normalization**. Production movement velocity is substantially larger than perception movement velocity by construction (production trials were thresholded at a fixed conservative value during window detection to identify vocal activity; see Dataset above), so a classifier given raw movement velocity would trivially separate the two conditions on velocity alone, which is uninformative to the question of whether the two kinematic profiles share a common shape. To remove velocity while preserving relative temporal shape, each trial’s movement velocity series (perception and production separately) was standardized (z-scored: mean-subtracted, divided by its own standard deviation) prior to feature extraction, so that all subsequent features were computed on unit-variance, zero-mean curves.

**Feature extraction**. From each standardized movement velocity series, the following features were extracted: peak value, its latency (proportion of trial duration to peak), and the coefficients of a degree-5 orthogonal polynomial fit to the standardized series over normalized

([0,1]) trial time, capturing temporal shape independently of trial duration (seven features total). Area-under-the-curve and mean-velocity features, used in the emotion-decoding analyses above, were not computed here, as within-trial z-scoring forces both to tend towards zero by construction and they would carry no discriminative information. Trial duration (frame count) was not included as a feature; because production was resampled to match its paired perception trial’s frame count, duration is identical between the two classes within every trial pair and cannot inform the perception/production distinction.

**Classification and cross-validation**. A binary classifier (regularized logistic regression, elastic net penalty, $\alpha=0.5$; ‘glmnet’, v4.1-8) was trained to distinguish perception from production trials from the seven standardized shape features. The regularization parameter ($\lambda$) was selected by nested, 5-fold cross-validation within each training fold, minimizing misclassification error. Model validation used leave-one-participant-out (LOPO) cross-validation: for each of 14 iterations, one participant’s trials (both perception and production) were held out entirely, the classifier was trained on the remaining 13 participants, and class predictions were generated for the held-out participant’s trials, so that no participant’s data informed their own classification. Features were centered and scaled using training-fold statistics only, applied to the held-out fold without any refitting. Classification performance was quantified as balanced accuracy (mean of perception and production recall), equal to 0.50 for an uninformative binary classifier with balanced classes.

**Permutation testing**. Statistical significance was assessed by permutation rather than assumed against nominal chance, as balanced accuracy under LOPO cross-validation with a regularized classifier is not guaranteed to equal 0.50 under the null. The perception/production label was shuffled within participant (preserving the 1:1 class balance within each participant) and the full LOPO pipeline was rerun on the shuffled labels; this was repeated 1000 times to build an empirical null distribution of balanced accuracy. An empirical p-value was computed as the proportion of permuted balanced accuracies meeting or exceeding the observed value, plus one, divided by the number of permutations plus one (one-sided, testing whether decoding exceeded chance). See results in table S12.

**Class-wise comparison**. To assess whether perception and production trials were equally well classified, recall (proportion of trials of each true class that were correctly classified) was compared between the two classes using a two-sample test for equality of proportions with continuity correction.

**Feature contribution**. To characterize which kinematic features distinguished the two classes, the classifier was refit once on the complete dataset (all 14 participants; a descriptive fit, not intended to generalize, and not used for any accuracy estimate above) and standardized model coefficients were inspected. Paired differences (perception minus production, matched by trial) for each feature were additionally tested with paired t-tests to characterize the direction and magnitude of the underlying kinematic difference in interpretable terms (table S12).

### Supplementary Figures

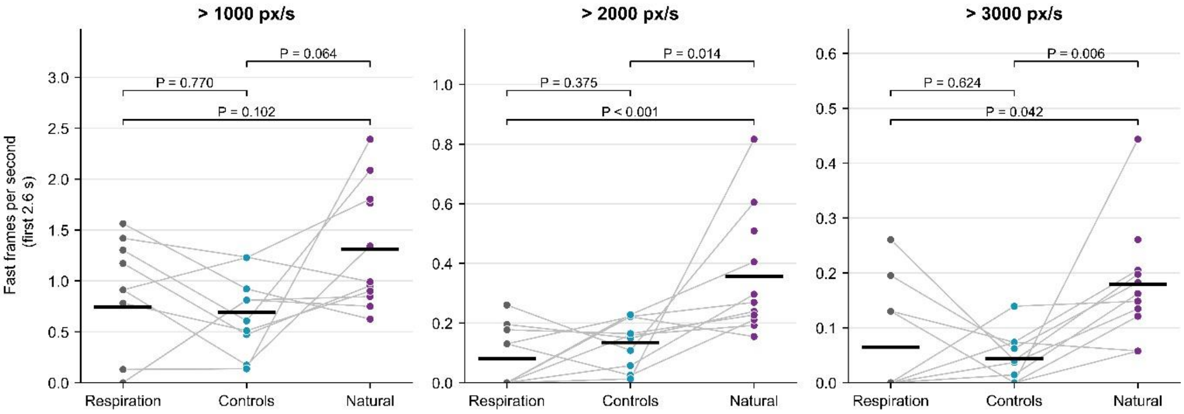



**Fig. S1. Large laryngeal movements during natural voices, acoustic controls and respiration**

Frames per second whose point-tracking velocity exceeded 1,000, 2,000 and 3,000 px/s in the first 2.6 s of the trials and of the respiration segments (recorded without sound before each perception run, starting at the end of an exhalation), per participant (dots; lines join each participant’s conditions; horizontal lines, means). Refresh frames corrected, frames in which the tracker lost its points omitted, no outlier rule. $N = 11$ participants with artefact-free respiration segments (acoustic controls, $n = 10$). $P$, paired Wilcoxon signed-rank tests.

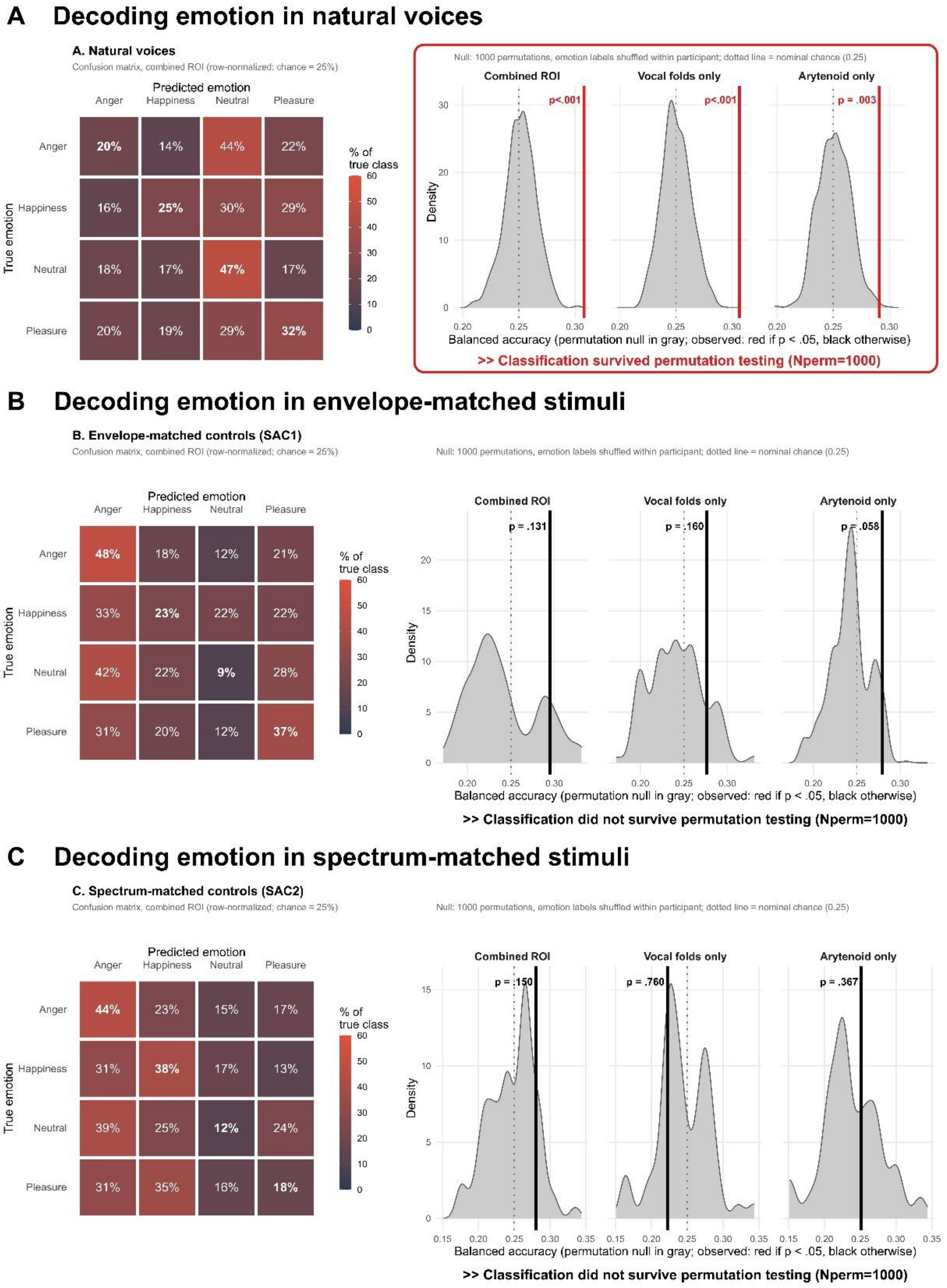


**Fig. S2. Decoding emotion category from single-trial laryngeal kinematics, by voice type**

**A**, Natural voices: row-normalized confusion matrix (combined ROI, left) and observed balanced accuracy against a permutation null built from 1000 label-shuffled reclassifications (right), shown for three feature sets (combined ROI, vocal folds only, arytenoid only). Decoding of the four emotion categories from single-trial kinematic features (peak, latency, area under the curve, mean flow magnitude, and degree-5 polynomial shape coefficients; Methods) exceeded chance (25%) in every feature set (combined ROI and vocal folds only, $P < 0.001$, the smallest attainable with 1000 permutations; arytenoid only, $P = 0.003$), driven mainly by the neutral and pleasure categories. **B**, Same analysis for envelope-matched controls (SAC1): decoding did not survive permutation testing in any feature set (all $P \geq 0.058$), though the confusion matrix shows above-chance recovery of anger (48%) and pleasure (37%), likely reflecting their distinctive envelope shape. **C**, Same analysis for spectrum-matched controls (SAC2): decoding likewise did not survive permutation testing in any feature set (all $P > 0.14$). Classification used leave-one-participant-out cross-validation with regularized multinomial logistic regression (Methods).

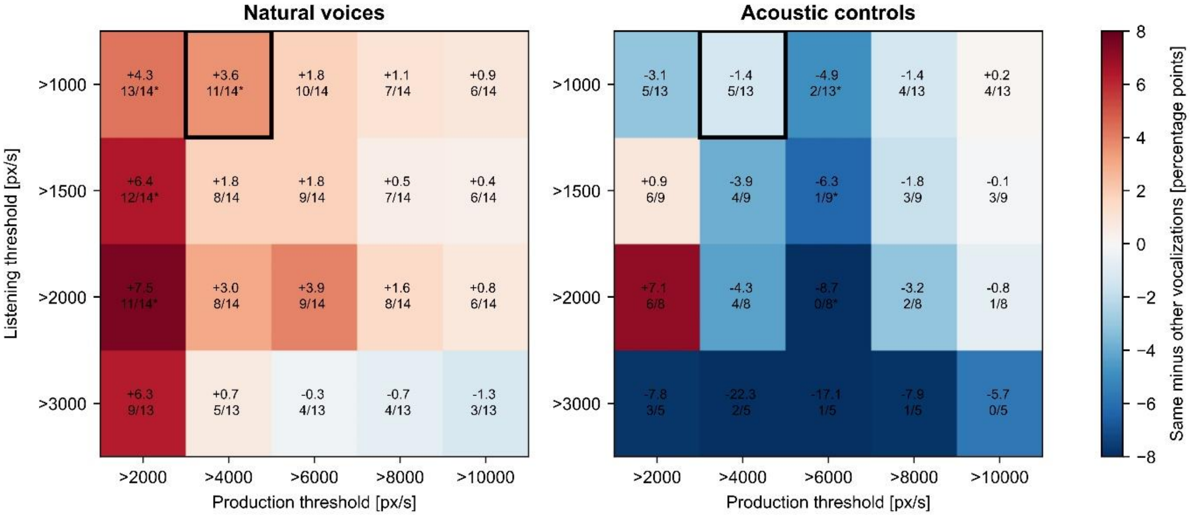


**Fig. S3. Perception–production coupling across movement thresholds**

Difference, in percentage points, between the share of fast listening movements that coincided (± 40 ms) with a fast movement in the participant’s production of the same vocalization and in their productions of the other vocalizations of the same emotion, for listening thresholds (rows) and production thresholds (columns). Numbers: mean difference and number of participants with a positive difference out of the number of participants included; * $P < 0.05$, Wilcoxon signed-rank test, uncorrected. Participants with fewer than three fast listening movements at a given listening threshold are omitted, so the framed cell for acoustic controls includes 13 of the 14 participants of the main analysis. Framed cell: thresholds fixed before testing and reported in the main text. Left, natural voices; right, acoustic controls (compared with the production of their original voice).

### Supplementary Tables

**Table S1. Model 1: existence of listening-related movements and acoustic robustness (trial level)**

| Term | df | Model 1 $\chi^2$ | Model 1 p | Model 1b $\chi^2$ | Model 1b p |
| --- | --- | --- | --- | --- | --- |
| Emotion | 3 | 18.67 | $3.2 \times 10^{-4}$ | 22.25 | $5.8 \times 10^{-5}$ |
| Voice type | 1 | 47.74 | $4.9 \times 10^{-12}$ | 59.00 | $1.6 \times 10^{-14}$ |
| Gender | 1 | 0.20 | .657 | 0.39 | .533 |
| Age | 1 | 0.19 | .664 | 0.24 | .627 |
| MAIA_EmoAware | 1 | 4.64 | .031 | 6.24 | .012 |
| MAIA_BodyListening | 1 | 0.94 | .332 | 1.23 | .267 |
| Emotion:Voice type | 3 | 9.26 | .026 | 12.82 | .005 |
| Voice type:MAIA_EmoAware | 1 | 0.38 | .539 | 0.64 | .425 |
| Voice type:MAIA_BodyListening | 1 | 0.07 | .788 | 0.27 | .604 |

Model 1: $R^2m = 0.11$, $R^2c = 0.34$. Model 1b (with the ten eGeMAPS acoustic covariates): $R^2m = 0.15$, $R^2c = 0.31$. Covariate effects of Model 1b are reported in table S3b. Empty cells: term not in that model. Type II Wald chi-square tests. † $P < 0.10$.

**Table S2. Per-emotion post-hoc contrasts, Model 1 Voice type effect (natural minus synthetic acoustic controls)**

| Emotion | Estimate | SE | df | t-ratio | p (Bonferroni) | d |
|---|---|---|---|---|---|---|
| Anger | 378 | 82.2 | 1588 | 4.604 | $<.0001$ | 0.50 |
| Happiness | 78 | 83.3 | 1588 | 0.934 | 1.00 | 0.10 |
| Neutral | 287 | 81.9 | 1588 | 3.505 | .0019 | 0.38 |
| Pleasure | 391 | 81.5 | 1588 | 4.797 | $<.0001$ | 0.51 |

Pairwise contrasts (natural minus synthetic acoustic controls) per emotion, estimated from Model 1, Bonferroni-corrected. Cohen’s d computed from the contrast estimate and model residual SD.

#### Table S3. eGeMAPS acoustic covariates: description and effects in Models 1b, 3 and 4

##### (a) Description

| Feature | Description | Aggregation | Unit |
| --- | --- | --- | --- |
| F3 frequency (mean) | Mean F3 formant frequency in voiced regions | Trial mean | Hz |
| F3 frequency (SD) | Normalized SD of F3 in voiced regions | Trial SD | Normalized |
| Alpha ratio (voiced) | Energy ratio between 1–5 kHz and 0–1 kHz in voiced regions | Trial mean | dB |
| Hammarberg index (voiced) | Energy ratio between 0–2 kHz and 2–5 kHz in voiced regions | Trial mean | dB |
| Slope 500–1500 Hz (voiced, mean) | Mean spectral slope in voiced regions | Trial mean | dB/Hz |
| Slope 500–1500 Hz (voiced, SD) | Normalized SD of spectral slope in voiced regions | Trial SD | Normalized |
| Alpha ratio (unvoiced) | Energy ratio between high and low bands in unvoiced regions | Trial mean | dB |
| Hammarberg index (unvoiced) | Energy ratio between 0–2 kHz and 2–5 kHz in unvoiced regions | Trial mean | dB |
| Slope 500–1500 Hz (unvoiced) | Spectral slope in unvoiced regions | Trial mean | dB/Hz |
| Mean voiced segment length | Mean duration of voiced segments per trial | Trial mean | s |

Features extracted with openSMILE v3.0 using the eGeMAPS set at 100 Hz, downsampled to 25 fps by averaging four consecutive 10 ms windows per video frame. All ten entered as trial-level fixed-effect covariates.

##### (b) Covariate effects ($\chi^2$, df=1, and p) in each model that includes them

| Covariate | Model 1b $\chi^2$ | p | Model 3 $\chi^2$ | p | Model 3 + MAIA $\chi^2$ | p | Model 4 $\chi^2$ | p |
| --- | --- | --- | --- | --- | --- | --- | --- | --- |
| F3 frequency (mean) | 0.89 | .346 | 3.74 | .0532 † | 3.48 | .0621 † | 0.21 | .6459 |
| F3 frequency (SD) | 0.37 | .541 | 12.80 | $3.5 \times 10^{-4}$ | 14.18 | $1.7 \times 10^{-4}$ | 1.06 | .3043 |
| Alpha ratio (voiced) | 10.83 | $1.0 \times 10^{-3}$ | 1.28 | .2577 | 1.33 | .2483 | 5.04 | .0248 |
| Hammarberg index (voiced) | 0.10 | .747 | 8.99 | .0027 | 8.63 | .0033 | 0.58 | .4461 |
| Slope 500–1500 Hz (voiced, mean) | 0.68 | .408 | 17.66 | $2.6 \times 10^{-5}$ | 17.91 | $2.3 \times 10^{-5}$ | 0.40 | .5295 |

| | | | | | | | | |
|---|---|---|---|---|---|---|---|---|
| Slope 500–1500 Hz (voiced, SD) | 3.91 | .048 | 4.72 | .0298 | 4.31 | .0379 | 1.70 | .1923 |
| Alpha ratio (unvoiced) | 1.50 | .221 | 22.49 | $2.1×10^{-6}$ | 22.79 | $1.8×10^{-6}$ | 2.02 | .1555 |
| Hammarberg index (unvoiced) | 0.20 | .653 | 0.53 | .4649 | 0.48 | .4904 | 2.13 | .1445 |
| Slope 500–1500 Hz (unvoiced) | 3.25 | .072 † | 20.17 | $7.1×10^{-6}$ | 19.84 | $8.4×10^{-6}$ | 0.84 | .3585 |
| Mean voiced segment length | 8.39 | .004 | 0.04 | .8338 | 0.04 | .8339 | 2.02 | .1549 |

Model 1b: table S1; Model 3 and Model 3 with interoception (MAIA): table S4; Model 4: table S8. Type II Wald chi-square tests. † $p<.10$.

**Table S4. Model 3: encoding of the acoustic profile (frame-level)**

| Term | df | Model 3 $\chi^2$ | Model 3 p | Model 3 + MAIA $\chi^2$ | Model 3 + MAIA p |
| --- | --- | --- | --- | --- | --- |
| Loudness | 1 | 102.94 | $<2.2\times10^{-16}$ | 102.83 | $<2.2\times10^{-16}$ |
| Voice type | 1 | 75.00 | $<2.2\times10^{-16}$ | 75.73 | $<2.2\times10^{-16}$ |
| Emotion | 3 | 12.33 | .0063 | 12.38 | .0062 |
| MAIA_EmoAware | 1 | | | 5.35 | .0208 |
| MAIA_BodyListening | 1 | | | 0.33 | .5680 |
| poly(Frame, 5) | 5 | 1512.25 | $<2.2\times10^{-16}$ | 1514.43 | $<2.2\times10^{-16}$ |
| Loudness:Voice type | 1 | 9.89 | .0017 | 10.30 | .0013 |
| Loudness:Emotion | 3 | 38.84 | $1.9\times10^{-8}$ | 38.37 | $2.4\times10^{-8}$ |
| Voice type:Emotion | 3 | 70.96 | $2.7\times10^{-15}$ | 69.46 | $5.6\times10^{-15}$ |
| Loudness:MAIA_EmoAware | 1 | | | 0.03 | .8660 |
| Voice type:MAIA_EmoAware | 1 | | | 0.05 | .8304 |
| Emotion:MAIA_EmoAware | 3 | | | 31.84 | $5.7\times10^{-7}$ |
| Loudness:MAIA_BodyListening | 1 | | | 0.49 | .4833 |
| Voice type:MAIA_BodyListening | 1 | | | 1.46 | .2272 |
| Emotion:MAIA_BodyListening | 3 | | | 29.39 | $1.9\times10^{-6}$ |
| Loudness:Voice type:Emotion | 3 | 9.44 | .0239 | 8.98 | .0296 |
| Loudness:Voice type:MAIA_EmoAware | 1 | | | 2.66 | .1026 |
| Loudness:Emotion:MAIA_EmoAware | 3 | | | 9.70 | .0213 |
| Voice type:Emotion:MAIA_EmoAware | 3 | | | 27.69 | $4.2\times10^{-6}$ |
| Loudness:Voice type:MAIA_BodyListening | 1 | | | 0.05 | .8194 |
| Loudness:Emotion:MAIA_BodyListening | 3 | | | 6.48 | .0906 † |
| Voice type:Emotion:MAIA_BodyListening | 3 | | | 24.55 | $1.9\times10^{-5}$ |
| Loudness:Voice type:Emotion:MAIA_EmoAware | 3 | | | 4.59 | .2040 |

| | | | | | |
|---|---|---|---|---|---|
| Loudness:Voice type:Emotion:MAIA_BodyListening | 3 | | | 11.54 | .0092 |

Model 3 (model3_encoding): $R^2m=0.03$, $R^2c=0.24$. Model 3 with interoception (model3_encoding_acoustics, the primary model of this family reported in the main text): $R^2m=0.07$, $R^2c=0.24$. Both include the ten eGeMAPS covariates, reported in table S3b. Empty cells: term not in that model. Type II Wald chi-square tests. † $p<.10$.

**Table S5. Per-emotion natural-minus-control contrasts (model3_encoding_acoustics)**

| Emotion | Estimate | SE | z | p | d |
|---|---|---|---|---|---|
| Anger | 66.1 | 7.65 | 8.638 | <.0001 | 0.28 |
| Happiness | 39.9 | 7.31 | 5.467 | <.0001 | 0.17 |
| Neutral | 49.1 | 7.60 | 6.464 | <.0001 | 0.21 |
| Pleasure | 76.2 | 7.25 | 10.504 | <.0001 | 0.33 |

Pairwise contrasts (natural minus synthetic acoustic controls) per emotion, estimated from Model 3 (model3_encoding_acoustics, the full model with interoception reported in the main text), averaged over two Loudness levels (0.5 and 2.0). Cohen's d computed from the contrast estimate and model3_encoding_acoustics residual SD.

**Table S6. Per-time-bin natural vs. acoustic control differences (model3_encoding_acoustics refit)**

| Bin | Time (ms) | Nat−Syn (px/s) | SE | p (raw) | p (BH-adjusted) |
|---|---|---|---|---|---|
| 1 | 120–240 | 34.63 | 8.42 | $3.88×10^{-5}$ | $4.66×10^{-5}$ |
| 2 | 240–440 | 23.35 | 7.80 | .003 | .003 |
| 3 | 440–640 | 31.00 | 7.61 | $4.58×10^{-5}$ | $5.00×10^{-5}$ |
| 4 | 640–840 | 45.49 | 7.34 | $5.73×10^{-10}$ | $7.64×10^{-10}$ |
| 5 | 840–1040 | 59.21 | 7.18 | $1.66×10^{-16}$ | $2.48×10^{-16}$ |
| 6 | 1040–1240 | 68.24 | 7.15 | $1.37×10^{-21}$ | $5.49×10^{-21}$ |
| 7 | 1240–1440 | 71.56 | 7.19 | $2.61×10^{-23}$ | $3.13×10^{-22}$ |
| 8 | 1440–1640 | 70.27 | 7.31 | $6.76×10^{-22}$ | $4.06×10^{-21}$ |
| 9 | 1640–1840 | 66.77 | 7.48 | $4.18×10^{-19}$ | $1.25×10^{-18}$ |
| 10 | 1840–2040 | 64.00 | 7.64 | $5.72×10^{-17}$ | $1.14×10^{-16}$ |
| 11 | 2040–2240 | 64.62 | 7.78 | $9.92×10^{-17}$ | $1.70×10^{-16}$ |
| 12 | 2240–2440 | 70.26 | 7.95 | $1.02×10^{-18}$ | $2.45×10^{-18}$ |

Natural minus pooled synthetic acoustic control (SAC1+SAC2) contrast in predicted movement velocity [px/s], per 5-frame time bin, from model3 encoding acoustics, refit with synthetic acoustic controls split into SAC1 and SAC2 and the control type × time interaction. Benjamini-Hochberg corrected across all 12 bins. Bins 1 and 3-12: $p<.001$; bin 2: $p=.003$.

**Table S7. Model 2: temporal dynamics, without and with interoception (frame-level)**

| Term | df | Base $\chi^2$ | Base p | Extended $\chi^2$ | Extended p |
|---|---|---|---|---|---|
| Emotion | 3 | 11.29 | .010 | 11.40 | .010 |
| Voice type | 1 | 69.59 | $<2.2×10^{-16}$ | 70.22 | $<2.2×10^{-16}$ |
| poly(Frame, 5) | 5 | 1384.84 | $<2.2×10^{-16}$ | 1391.52 | $<2.2×10^{-16}$ |
| Gender | 1 | 0.45 | .504 | 0.17 | .682 |
| Age | 1 | 0.35 | .557 | 0.03 | .853 |
| MAIA_EmoAware | 1 | | | 5.09 | .024 |
| MAIA_BodyListening | 1 | | | 0.30 | .587 |
| Emotion:Voice type | 3 | 77.02 | $<2.2×10^{-16}$ | 75.21 | $3.3×10^{-16}$ |
| Emotion:poly(Frame, 5) | 15 | 288.37 | $<2.2×10^{-16}$ | 289.62 | $<2.2×10^{-16}$ |
| Voice type:poly(Frame, 5) | 5 | 11.38 | .044 | 13.06 | .023 |
| Voice type:MAIA_EmoAware | 1 | | | 0.03 | .852 |
| Voice type:MAIA_BodyListening | 1 | | | 1.52 | .217 |
| Emotion:MAIA_EmoAware | 3 | | | 33.76 | $2.2×10^{-7}$ |
| poly(Frame, 5):MAIA_EmoAware | 5 | | | 44.49 | $1.8×10^{-8}$ |
| Emotion:MAIA_BodyListening | 3 | | | 29.35 | $1.9×10^{-6}$ |
| poly(Frame, 5):MAIA_BodyListening | 5 | | | 2.42 | .789 |
| Emotion:Voice type:poly(Frame, 5) | 15 | 94.99 | $1.2×10^{-13}$ | 93.26 | $2.4×10^{-13}$ |
| Emotion:Voice type:MAIA_EmoAware | 3 | | | 23.89 | $2.6×10^{-5}$ |
| Emotion:Voice type:MAIA_BodyListening | 3 | | | 23.16 | $3.7×10^{-5}$ |
| Emotion:poly(Frame, 5):MAIA_EmoAware | 15 | | | 44.24 | $1.0×10^{-4}$ |
| Voice type:poly(Frame, 5):MAIA_EmoAware | 5 | | | 18.14 | .003 |

| | | | | | |
|---|---|---|---|---|---|
| Emotion:poly(Frame, 5):MAIA_BodyListening | 15 | | | 53.27 | $3.5×10^{-6}$ |
| Voice type:poly(Frame, 5):MAIA_BodyListening | 5 | | | 5.38 | .372 |
| Emotion:Voice type:poly(Frame, 5):MAIA_EmoAware | 15 | | | 85.42 | $7.0×10^{-12}$ |
| Emotion:Voice type:poly(Frame, 5):MAIA_BodyListening | 15 | | | 42.68 | $1.8×10^{-4}$ |

Base model (model2_base): $R^2m=0.03$, $R^2c=0.24$. Extended model with interoception (model2_extended): $R^2m=0.08$, $R^2c=0.24$. Empty cells: term not in that model. Type II Wald chi-square tests. † $p<.10$.

**Table S8. Model 4: data-driven spatial region (frame-level)**

| Term | $\chi^2$ | df | p |
| --- | --- | --- | --- |
| Loudness | 286.67 | 1 | $<2.2\times10^{-16}$ |
| Voice type | 46.62 | 1 | $8.6\times10^{-12}$ |
| Emotion | 1.25 | 3 | .7406 |
| MAIA_EmoAware | 6.92 | 1 | .0085 |
| MAIA_BodyListening | 1.80 | 1 | .1791 |
| poly(Frame, 5) | 9055.90 | 5 | $<2.2\times10^{-16}$ |
| GlottalRatio | 1.10 | 1 | .2948 |
| Loudness:Voice type | 49.97 | 1 | $1.6\times10^{-12}$ |
| Loudness:Emotion | 117.17 | 3 | $<2.2\times10^{-16}$ |
| Voice type:Emotion | 1.82 | 3 | .6103 |
| Loudness:MAIA_EmoAware | 0.69 | 1 | .4048 |
| Voice type:MAIA_EmoAware | 3.42 | 1 | .0643 † |
| Emotion:MAIA_EmoAware | 4.37 | 3 | .2244 |
| Loudness:MAIA_BodyListening | 0.09 | 1 | .7610 |
| Voice type:MAIA_BodyListening | 1.62 | 1 | .2034 |
| Emotion:MAIA_BodyListening | 2.10 | 3 | .5514 |
| Loudness:Voice type:Emotion | 12.26 | 3 | .0066 |
| Loudness:Voice type:MAIA_EmoAware | 0.07 | 1 | .7869 |
| Loudness:Emotion:MAIA_EmoAware | 18.58 | 3 | $3.3\times10^{-4}$ |
| Voice type:Emotion:MAIA_EmoAware | 1.48 | 3 | .6876 |
| Loudness:Voice type:MAIA_BodyListening | 0.75 | 1 | .3850 |
| Loudness:Emotion:MAIA_BodyListening | 6.55 | 3 | .0876 † |
| Voice type:Emotion:MAIA_BodyListening | 0.20 | 3 | .9772 |
| Loudness:Voice type:Emotion:MAIA_EmoAware | 7.40 | 3 | .0602 † |
| Loudness:Voice type:Emotion:MAIA_BodyListening | 6.77 | 3 | .0794 † |

$R^2m=0.11$, $R^2c=0.29$. The model includes the ten eGeMAPS covariates, reported in table S3b. Type II Wald chi-square tests. † $p<.10$. Dependent variable: flow magnitude within the leave-one-out spatial mask.

#### Table S9. Sensitivity analysis: by-participant random slopes (Models 1–4b)

##### (a) Likelihood-ratio tests of the random slopes

| Model | Random slopes added | $\chi^2$ | df | p |
|---|---|---|---|---|
| Model 1 | Voice type \| participant | 15.95 | 2 | $3.4 \times 10^{-4}$ |
| Model 2 base | Voice type \| participant | 29.65 | 2 | $3.6 \times 10^{-7}$ |
| Model 2 extended | Voice type \| participant | 27.33 | 2 | $1.2 \times 10^{-6}$ |
| Model 3 (table S4) | Voice type + loudness \| participant | 53.59 | 3 | $1.4 \times 10^{-11}$ |
| Model 3 + MAIA (table S4) | Voice type + loudness \| participant | 49.13 | 3 | $1.2 \times 10^{-10}$ |
| Model 4 | Voice type + loudness \| participant | 79.60 | 3 | $<2.2 \times 10^{-16}$ |
| Model 4b | Voice type × region \| participant | 11522.80 | 9 | $<2.2 \times 10^{-16}$ |

Each reported model (random intercepts for participant and trial) was compared with the same model extended by the by-participant random slopes listed (maximum likelihood). All extended models converged without singular fit.

##### (b) Key fixed effects under both random-effects structures

| Model | Effect | $\chi^2$ (df), intercepts only | p | $\chi^2$, with slopes | p |
| --- | --- | --- | --- | --- | --- |
| Model 1 | Voice type | 47.74 (1) | $4.9 \times 10^{-12}$ | 11.56 | $6.7 \times 10^{-4}$ |
| Model 1 | Emotion × Voice type | 9.26 (3) | .026 | 9.27 | .026 |
| Model 1 | Voice type × EmoAware | 0.38 (1) | .539 | 0.08 | .778 |
| Model 1 | Voice type × BodyListening | 0.07 (1) | .788 | 0.01 | .903 |
| Model 2 | Voice type | 69.59 (1) | $<2.2 \times 10^{-16}$ | 15.98 | $6.4 \times 10^{-5}$ |
| Model 2 base | Emotion × Voice type | 77.02 (3) | $<2.2 \times 10^{-16}$ | 77.12 | $<2.2 \times 10^{-16}$ |
| Model 2 base | Emotion × Voice type × poly(Frame, 5) | 94.99 (15) | $1.2 \times 10^{-13}$ | 94.96 | $1.2 \times 10^{-13}$ |
| Model 2 extended | Voice type | 70.22 (1) | $<2.2 \times 10^{-16}$ | 17.03 | $3.7 \times 10^{-5}$ |
| Model 2 extended | EmoAware | 5.09 (1) | .024 | 5.09 | .024 |
| Model 2 extended | Emotion × Voice type × EmoAware | 23.89 (3) | $2.6 \times 10^{-5}$ | 23.87 | $2.7 \times 10^{-5}$ |
| Model 2 extended | Emotion × Voice type × poly(Frame, 5) × EmoAware | 85.42 (15) | $7.0 \times 10^{-12}$ | 85.40 | $7.1 \times 10^{-12}$ |
| Model 2 extended | Emotion × Voice type × poly(Frame, 5) × BodyListening | 42.68 (15) | $1.8 \times 10^{-4}$ | 42.65 | $1.8 \times 10^{-4}$ |
| Model 3 (table S4) | Loudness | 102.94 (1) | $<2.2 \times 10^{-16}$ | 42.55 | $6.9 \times 10^{-11}$ |
| Model 3 (table S4) | Voice type | 75.00 (1) | $<2.2 \times 10^{-16}$ | 17.22 | $3.3 \times 10^{-5}$ |
| Model 3 (table S4) | Loudness × Voice type | 9.89 (1) | .002 | 11.63 | $6.5 \times 10^{-4}$ |
| Model 3 (table S4) | Voice type × Emotion | 70.96 (3) | $2.7 \times 10^{-15}$ | 71.37 | $2.2 \times 10^{-15}$ |
| Model 3 (table S4) | Loudness × Voice type × Emotion | 9.44 (3) | .024 | 9.23 | .026 |
| Model 3 + MAIA (table S4) | Loudness | 102.83 (1) | $<2.2 \times 10^{-16}$ | 45.32 | $1.7 \times 10^{-11}$ |

| | | | | | |
|---|---|---|---|---|---|
| Model 3 + MAIA (table S4) | Voice type | 75.73 (1) | $<2.2×10^{-16}$ | 18.30 | $1.9×10^{-5}$ |
| Model 3 + MAIA (table S4) | Loudness × Voice type | 10.30 (1) | .001 | 11.51 | $6.9×10^{-4}$ |
| Model 3 + MAIA (table S4) | Voice type × Emotion | 69.46 (3) | $5.6×10^{-15}$ | 69.87 | $4.6×10^{-15}$ |
| Model 3 + MAIA (table S4) | Loudness × Voice type × Emotion | 8.98 (3) | .030 | 8.80 | .032 |
| Model 3 + MAIA (table S4) | EmoAware | 5.35 (1) | .021 | 5.29 | .021 |
| Model 3 + MAIA (table S4) | Loudness × Voice type × Emotion × BodyListening | 11.54 (3) | .009 | 11.50 | .009 |
| Model 4 | Loudness | 286.67 (1) | $<2.2×10^{-16}$ | 194.24 | $<2.2×10^{-16}$ |
| Model 4 | Voice type | 46.62 (1) | $8.6×10^{-12}$ | 4.49 | .034 |
| Model 4 | Loudness × Voice type | 49.97 (1) | $1.6×10^{-12}$ | 49.39 | $2.1×10^{-12}$ |
| Model 4 | Voice type × Emotion | 1.82 (3) | .610 | 1.96 | .580 |
| Model 4 | Loudness × Voice type × Emotion | 12.26 (3) | .007 | 12.18 | .007 |
| Model 4 | EmoAware | 6.92 (1) | .009 | 6.71 | .010 |
| Model 4 | Voice type × EmoAware | 3.42 (1) | .064 † | 0.39 | .530 |
| Model 4 | Voice type × Emotion × EmoAware | 1.48 (3) | .688 | 1.55 | .671 |
| Model 4b | Loudness | 0.00 (1) | .993 | 0.01 | .903 |
| Model 4b | Voice type | 27.77 (1) | $1.4×10^{-7}$ | 3.28 | .070 † |
| Model 4b | Region | 9752.18 (1) | $<2.2×10^{-16}$ | 19.62 | $9.4×10^{-6}$ |
| Model 4b | Voice type × Emotion | 4.42 (3) | .219 | 4.74 | .192 |
| Model 4b | Voice type × Region | 17.56 (1) | $2.8×10^{-5}$ | 0.37 | .541 |
| Model 4b | Voice type × Emotion × Region | 19.57 (3) | $2.1×10^{-4}$ | 39.39 | $1.4×10^{-8}$ |

Type II Wald chi-square tests. † $P < 0.10$. Participant ‘p01’ contributed natural-voice trials only (no control recording) and informs the voice-type effects through the random intercept only.

**(c) Model 4b with random slopes: voice type contrasts per region, and region interaction**

| Region | Estimate | SE | z | p | d |
| --- | --- | --- | --- | --- | --- |
| Vocal Folds | 0.256 | 0.149 | 1.71 | .087 † | 0.225 |
| Arytenoid | 0.137 | 0.122 | 1.12 | .261 | 0.120 |
| Vocal Folds vs. Arytenoid | 0.119 | 0.175 | 0.68 | .494 | 0.105 |

Natural minus synthetic acoustic controls, from the model with by-participant random slopes for voice type, region and their interaction (compare table S10b). Cohen's d computed as estimate / model residual SD.

**(d) Model 4b with random slopes: voice type × region × emotion contrasts**

| Region | Emotion | Estimate | SE | z | p | d |
| --- | --- | --- | --- | --- | --- | --- |
| Vocal Folds | anger | 0.391 | 0.162 | 2.41 | .016 | 0.344 |
| Arytenoid | anger | 0.248 | 0.135 | 1.83 | .067 † | 0.218 |
| Vocal Folds | happiness | 0.289 | 0.161 | 1.80 | .072 † | 0.254 |
| Arytenoid | happiness | 0.052 | 0.135 | 0.38 | .702 | 0.045 |
| Vocal Folds | neutral | 0.185 | 0.162 | 1.14 | .252 | 0.163 |
| Arytenoid | neutral | 0.064 | 0.136 | 0.47 | .635 | 0.057 |
| Vocal Folds | pleasure | 0.159 | 0.160 | 0.99 | .320 | 0.140 |
| Arytenoid | pleasure | 0.183 | 0.134 | 1.37 | .172 | 0.161 |

Natural minus synthetic acoustic controls (compare table S10c). Uncorrected $P$. † $P < 0.10$.

#### Table S10. Model 4b: vocal folds vs. arytenoid cartilages (frame-level)

##### (a) Model effects

| Term | $\chi^2$ | df | p |
| --- | --- | --- | --- |
| Loudness | 0.00 | 1 | .993 |
| Voice type | 27.77 | 1 | $1.4 \times 10^{-7}$ |
| Emotion | 5.24 | 3 | .155 |
| ROI | 9752.18 | 1 | $<2.2 \times 10^{-16}$ |
| Frame | 0.01 | 1 | .916 |
| MAIA_EmoAware | 0.01 | 1 | .929 |
| MAIA_BodyListening | 0.29 | 1 | .587 |
| Loudness:Voice type | 1.47 | 1 | .225 |
| Loudness:Emotion | 8.74 | 3 | .033 |
| Voice type:Emotion | 4.42 | 3 | .219 |
| Loudness:ROI | 5.05 | 1 | .025 |
| Voice type:ROI | 17.56 | 1 | $2.8 \times 10^{-5}$ |
| Emotion:ROI | 44.51 | 3 | $1.2 \times 10^{-9}$ |
| Voice type:Frame | 9.37 | 1 | .002 |
| ROI:Frame | 0.09 | 1 | .760 |
| Voice type:MAIA_EmoAware | 0.18 | 1 | .674 |
| ROI:MAIA_EmoAware | 1776.76 | 1 | $<2.2 \times 10^{-16}$ |
| Loudness:Voice type:Emotion | 10.20 | 3 | .017 |
| Loudness:Voice type:ROI | 4.11 | 1 | .043 |
| Loudness:Emotion:ROI | 6.78 | 3 | .079 † |
| Voice type:Emotion:ROI | 19.57 | 3 | $2.1 \times 10^{-4}$ |
| Voice type:ROI:Frame | 3.69 | 1 | .055 † |
| Loudness:Voice type:Emotion:ROI | 5.47 | 3 | .141 |

$R^2m=0.08$, $R^2c=0.29$. Type II Wald chi-square tests. † $p<.10$. Dependent variable: flow magnitude within the registered anatomical mask. The same model with by-participant random slopes is reported in table S9.

**(b) Voice type contrasts collapsed across emotion, and region interaction**

| Region | Estimate | SE | z | p | d |
| --- | --- | --- | --- | --- | --- |
| Vocal Folds | 0.153 | 0.037 | 4.15 | <.0001 | 0.129 |
| Arytenoid | 0.207 | 0.036 | 5.77 | <.0001 | 0.174 |
| Vocal Folds vs. Arytenoid (interaction) | -0.054 | 0.017 | -3.201 | 0.0014 | -0.045 |

Pairwise contrasts (natural minus synthetic acoustic controls) per region. Cohen's d computed as estimate / model residual SD. Type II Wald chi-square tests.

**(c) Voice type × region × Emotion contrasts (natural minus synthetic acoustic controls)**

| Region | Emotion | Estimate | SE | z | p | d |
| --- | --- | --- | --- | --- | --- | --- |
| Vocal Folds | anger | 0.303 | 0.075 | 4.05 | <.0001 | 0.255 |
| Arytenoid | anger | 0.305 | 0.072 | 4.24 | <.0001 | 0.257 |
| Vocal Folds | happiness | 0.174 | 0.072 | 2.43 | 0.0151 | 0.146 |
| Arytenoid | happiness | 0.174 | 0.070 | 2.48 | 0.0130 | 0.146 |
| Vocal Folds | neutral | 0.084 | 0.074 | 1.14 | 0.2538 | 0.071 |
| Arytenoid | neutral | 0.123 | 0.072 | 1.71 | 0.0874 † | 0.104 |
| Vocal Folds | pleasure | 0.051 | 0.071 | 0.72 | 0.4693 | 0.043 |
| Arytenoid | pleasure | 0.227 | 0.069 | 3.26 | 0.0011 | 0.191 |

All eight region × emotion combinations shown. Cohen's d computed as estimate / model residual SD. Type II Wald chi-square tests. † $p<.10$.

#### Table S11. Emotional awareness moderation of the natural-minus-control difference (Models 2 and 4)

##### (a) Model 2 extended: movement velocity [px/s]

| Emotion | MAIA_EmoAware | Estimate | SE | z | p |
|---|---|---|---|---|---|
| Anger | Low (2.72) | 62.80 | 14.99 | 4.19 | <.0001 |
| Anger | Mid (3.64) | 55.30 | 9.53 | 5.81 | <.0001 |
| Anger | High (4.55) | 47.80 | 15.65 | 3.06 | .002 |
| Happiness | Low (2.72) | 12.10 | 12.76 | 0.95 | .343 |
| Happiness | Mid (3.64) | 36.20 | 8.15 | 4.44 | <.0001 |
| Happiness | High (4.55) | 60.30 | 13.45 | 4.49 | <.0001 |
| Neutral | Low (2.72) | 78.10 | 14.60 | 5.35 | <.0001 |
| Neutral | Mid (3.64) | 59.60 | 9.30 | 6.41 | <.0001 |
| Neutral | High (4.55) | 41.00 | 15.31 | 2.68 | .007 |
| Pleasure | Low (2.72) | 32.00 | 13.38 | 2.39 | .017 |
| Pleasure | Mid (3.64) | 63.30 | 8.53 | 7.42 | <.0001 |
| Pleasure | High (4.55) | 94.60 | 14.07 | 6.73 | <.0001 |

##### (b) Model 4, data-driven region: flow magnitude [px/frame]

| Emotion | MAIA_EmoAware | Estimate | SE | z | p |
|---|---|---|---|---|---|
| Anger | Low (2.72) | 0.410 | 0.200 | 2.05 | .0403 |
| Anger | Mid (3.64) | 0.499 | 0.128 | 3.89 | $1.0 \times 10^{-4}$ |
| Anger | High (4.55) | 0.589 | 0.210 | 2.80 | .0051 |
| Happiness | Low (2.72) | 0.092 | 0.197 | 0.47 | .6391 |
| Happiness | Mid (3.64) | 0.246 | 0.127 | 1.94 | .0525 † |
| Happiness | High (4.55) | 0.400 | 0.208 | 1.92 | .0548 † |
| Neutral | Low (2.72) | 0.439 | 0.201 | 2.19 | .0288 |
| Neutral | Mid (3.64) | 0.482 | 0.128 | 3.77 | $1.6 \times 10^{-4}$ |
| Neutral | High (4.55) | 0.526 | 0.211 | 2.49 | .0127 |
| Pleasure | Low (2.72) | 0.115 | 0.194 | 0.60 | .5517 |

| | | | | | |
|---|---|---|---|---|---|
| Pleasure | Mid (3.64) | 0.429 | 0.124 | 3.46 | $5.4 \times 10^{-4}$ |
| Pleasure | High (4.55) | 0.743 | 0.204 | 3.63 | $2.8 \times 10^{-4}$ |

Natural minus synthetic acoustic controls, estimated marginal mean contrasts at three representative levels of emotional awareness (mean −1 SD, mean, mean +1 SD). † $p<.10$. Panel (b): with by-participant random slopes for voice type and loudness, only the anger and neutral contrasts at the mid level and the pleasure contrast at the high level remain significant ($p=.038$, $p=.041$ and $p=.045$).

#### Table S12. Decoding analysis: perception vs. production classification

##### (a) Overall decoding accuracy vs. permutation null

| Observed BA | Null mean | Null SD | Null 95th pct. | n perm. | p |
| --- | --- | --- | --- | --- | --- |
| 63.7% | 50.04% | 1.29% | 52.1% | 1000 | <.001 |

BA=balanced accuracy. Observed balanced accuracy (63.7%) against a null distribution built from 1000 label permutations. With 1000 permutations, the smallest attainable $p$ is 1/1001, namely $p<.001$.

##### (b) Feature importance (perception vs. production, paired)

| Feature | Coef. | Mean perc. | Mean prod. | Paired diff. | SD diff. | d (paired) | p |
| --- | --- | --- | --- | --- | --- | --- | --- |
| peak | 0.591 | 2.552 | 2.974 | −0.422 | 0.959 | −0.440 | $2.0×10^{-44}$ |
| poly2 | −0.506 | 0.038 | −0.924 | 0.962 | 2.642 | 0.364 | $9.2×10^{-32}$ |
| poly1 | 0.145 | −0.052 | 0.057 | −0.109 | 3.082 | −0.035 | .241 |
| latency | −0.141 | 0.516 | 0.497 | 0.020 | 0.419 | 0.047 | .118 |
| poly3 | 0.124 | −0.013 | 0.220 | −0.233 | 2.345 | −0.099 | $9.8×10^{-4}$ |
| poly5 | −0.108 | 0.099 | −0.104 | 0.203 | 1.802 | 0.113 | $1.9×10^{-4}$ |
| poly4 | 0.054 | −0.085 | 0.287 | −0.372 | 2.018 | −0.184 | $1.3×10^{-9}$ |

Rows ordered by absolute coefficient. Paired t-tests comparing each feature’s value between matched perception and production trials; Cohen’s d computed on the paired difference. peak and poly2 show the largest paired effect sizes, consistent with production peaking more sharply than perception after magnitude normalization. Latency and poly1 are not significant discriminators ($p=.118$ and $p=.241$).

##### (c) Per-class accuracy and perception vs. production comparison

| Class | Correct | N | Accuracy | 95% CI (prop. test) | $\chi^2(1)$, p |
| --- | --- | --- | --- | --- | --- |
| Perception | 727 | 1105 | 65.8% | | |
| Production | 681 | 1105 | 61.6% | | |
| Perception − Production | | | 4.2 pp | [0.07, 8.26] pp | 3.96, .047 |

Leave-one-participant-out classification. Two-sample test for equality of proportions (with continuity correction) comparing perception and production accuracy: $\chi^2(1)=3.96$, $p=0.047$—perception trials were classified slightly more accurately than production trials. Balanced accuracy in panel (a) is the mean of the two class accuracies ((65.8% + 61.6%)/2=63.7%).

### Supplementary Movie

#### Movie S1. Vocal tract movements during natural emotional voice perception, per participant

Movie S1 shows representative endoscopic raw trial videos from two participants for all emotions, with identity-matched acoustic control trials for comparison. Because of the procedures used to generate the controls, these stimuli can be slightly shorter or longer than the original natural voices. The video also illustrates individual differences in vocal tract reactions and anatomy. Participants neither felt movements in the vocal tract nor voluntarily acted on vocal tract muscles, so the responses were automatic and unconscious. The full video can be downloaded from: https://doi.org/10.26037/yareta:wcxzxkzgmbfirje6sw43tmddva.
